# *TMEM230*, a putative gene linked to Parkinson’s disease, encodes a Golgi complex-resident protein that regulates Golgi morphology and dopaminergic neurodegeneration

**DOI:** 10.64898/2026.12.08.772317

**Authors:** Vanessa Howland, Alexis Bergsma, Kayla A. Sipple, Emily Wolfrum, An Phu Tran Nguyen, Jordan Rowlands, Darren J. Moore

## Abstract

*TMEM230* mutations were identified as a putative cause of autosomal dominant, late-onset Parkinson’s disease (PD) in a single North American family, but replication studies have so far failed to confirm pathogenic variants in additional PD cohorts, and the protein is of unknown molecular function. To explore the function of TMEM230, we mapped the proximal interactome of the common 120-residue isoform in human neural cells. We find that TMEM230 interacts with or is in close proximity to multiple proteins that form the machinery for sorting and fusion of vesicles between the *trans*-Golgi network and endosomes, recovering the COG complex, the core retromer complex, and most endosomal and *trans*-Golgi SNAREs. We further find that exogenous and endogenous TMEM230 localizes principally to the Golgi complex. TMEM230 therefore represents a resident protein of the Golgi-endosome sorting route. Overexpression of TMEM230 variants in SH-SY5Y cells induces the expansion and dispersion of the Golgi complex at both *cis* and *trans* faces, that is largely equivalent between wild-type protein and three putative PD-linked variants (R78L, 121Wext*5, 121PGext*5). AAV2/6-mediated expression of human TMEM230 variants in the substantia nigra of adult rats reproduces Golgi remodeling in dopaminergic neurons and, at higher viral titers, induces the loss of striatal dopaminergic nerve terminals and nigral neurons but in the absence of neuroinflammation, α-synuclein pathology or motor deficits at 12 weeks post-delivery. No degenerative phenotypes emerge at lower viral titers confirming a dose-dependent pathogenic effect of TMEM230 expression rather than as a consequence of non-specific viral toxicity. The putative PD-linked R78L variant is less damaging than wild-type TMEM230 at matched expression levels in this rat model, an outcome more readily reconciled with a partial loss-of-function than with a toxic gain-of-function mechanism. Dopaminergic neurons are therefore vulnerable to perturbation of Golgi-endosome sorting pathways induced by TMEM230 dosage alone, and defining its molecular function at these organelle membranes would clarify this vulnerability irrespective of whether *TMEM230* mutations are causal for PD.

## Introduction

Parkinson’s disease (PD) is a neurodegenerative disorder characterized by the loss of dopaminergic neurons in the substantia nigra pars compacta (SNpc) and the accumulation of α-synuclein (αSyn), the predominant protein component of Lewy body pathology. While the etiology of PD remains unknown, single gene mutations account for approximately 5 to 10% of cases^1,2^ and provide important insight into the mechanisms that drive neurodegeneration. Autosomal dominant PD is caused by mutations in *SNCA*, *LRRK2*, *VPS35* and *RAB32*, and autosomal recessive disease by biallelic mutations in *PRKN*, *PINK1*, *ATP13A2* and *DJ-1*, and many of these genes converge upon endolysosomal and vesicular trafficking^1^. An increasing number of additional loci have been implicated in familial and sporadic PD, but for most, the pathogenic mechanism has not been established.

In 2016, Deng and colleagues identified four PD-linked mutations in *TMEM230*^3^ which encodes a small transmembrane protein of unresolved molecular function. A p.R141L variant was reported to segregate with autosomal dominant, Lewy body-confirmed PD in a large North American family of European ancestry. Three further variants, p.Y92C and the C-terminal extensions p.*184Wext*5 (Wext) and p.*184PGext*5 (PGext), were identified in additional PD index cases from North American and Chinese cohorts^3^. Subsequent genetic screening across Chinese^4–9^, Taiwanese^10^, European^11–15^ and North American Caucasian^16^ PD cohorts largely failed to identify pathogenic *TMEM230* variants at a meaningful frequency, although rare variants have since been reported in early-onset PD^17^. An alternative *DNAJC13* mutation was nominated in the original North American kindred^18^, but this did not fully segregate with disease. However, a subsequent multi-ancestry burden analysis of AMP-PD and GP2, comprising more than 46,000 cases, found no association between rare *DNAJC13* variants and PD, leaving that candidate without independent genetic support^19^. The failure of replication studies, combined with the alternative candidate mutation, has cast doubt on *TMEM230* as a causal PD gene^20–22^. Mechanistic studies are therefore required to determine whether these mutations can drive dopaminergic neurodegeneration, thereby informing our understanding of PD pathogenesis and lending credibility to *TMEM230* as an authentic PD-linked gene.

Studies in transfected cell lines report that TMEM230 localizes to the syntaxin-6 (STX6)-positive *trans*-Golgi network (TGN)^23^. It also co-localizes with VMAT2-positive synaptic vesicles and with VPS35-, Rab11- and Rab5-positive endosomes, where it has been suggested to be required for Rab8a-mediated secretory vesicle trafficking, retromer sorting, and secretory autophagy^23^. TMEM230 has also been detected within Lewy bodies and Lewy neurites in brains with sporadic PD and dementia with Lewy bodies (DLB)^3^. This places the protein within the pathological process, although it is not known whether it contributes to protein aggregate formation or is simply sequestered into inclusions.

Functional studies indicate that cells are sensitive to altering TMEM230 levels in both directions, but do not establish whether the PD-linked mutations act by gain- or loss-of-function mechanisms. Depletion of TMEM230 reduces Rab8a levels, impairs CI-M6PR trafficking, and inhibits secretion of Golgi-derived immature lysosomal hydrolases, and the PD-linked variants reproduce several of these deficits^23^. Conversely, overexpression of either wild-type (WT) or mutant TMEM230 induces apoptotic neuronal death^24^ and impairs retrograde axonal mitochondrial transport^25^, with mutant protein more toxic than WT in each case. In *Drosophila* dopaminergic neurons, the C-terminal extension variants produce age-dependent locomotor decline with reduced TH protein, rescued by VPS35 co-expression and worsened by VPS35 knockdown^26^, whereas *TMEM230* knockout rats develop neither dopaminergic neuronal loss nor motor impairment with age^27^.

Altered Golgi architecture, most often reported as fragmentation, is a common feature of neurodegeneration^28^. Nigral dopaminergic neurons are particularly vulnerable to trafficking disruption because of their extensive arborization^29^ and depend on directional Golgi-mediated transport to maintain axonal and dendritic identity^30^. In PD, Golgi fragmentation occurs specifically in dopaminergic neurons of the SNpc, and is more common in neurons containing pale bodies than in those with mature Lewy bodies, placing it as an early feature during inclusion formation^31^. In cellular models, Golgi fragmentation precedes α-synuclein aggregation and coincides with altered levels of Rab1, Rab2, Rab8, and STX5^32^. TMEM230 has been implicated in Golgi-derived vesicle secretion, yet Golgi morphology has not been examined in any TMEM230 model, so we treated Golgi architecture as an unbiased readout of secretory-pathway perturbation.

Despite these studies, the function of TMEM230 remains unclear, and the pathogenic potential of the PD-linked *TMEM230* variants has not been evaluated in a mammalian system *in vivo*. Here, we first defined the proximity protein interactome of TMEM230 to understand its cellular context and we unilaterally delivered AAV2/6 vectors expressing V5-tagged human TMEM230 variants (WT, R78L, 121Wext*5 or 121PGext*5) into the substantia nigra of adult rats across two cohorts of escalating viral titer. Each variant was modeled in the shorter canonical isoform 2 of TMEM230 (C-terminal 120 residues), the predominantly expressed form, which is conserved across species^3^. Accordingly, pathogenic variants are named by their isoform 2 residue for the remainder of this study. Striatal TH-positive fiber density, nigral dopaminergic neuronal counts, Golgi morphology in transduced neurons, and neuropathological markers were assessed after 12 weeks. We find that overexpression of wild-type TMEM230 induces nigrostriatal dopaminergic neurodegeneration in the higher titer cohort, together with expansion and dispersal of the Golgi complex in dopaminergic neurons, whereas the PD-linked R78L variant induces significantly less neurodegeneration.

## Results

### The TMEM230 proximity interactome is enriched for Golgi and endolysosomal proteins

TMEM230 is a small two-pass transmembrane protein of unresolved molecular function, so we first explored its protein neighborhood to gain further biological insight. Detergent-based affinity purification methods often fail to adequately capture weak or transient associations typical of membrane trafficking, so we used ascorbate peroxidase 2 (APEX2)-based proximity labeling, which covalently tags neighboring proteins with biotin *in situ* in live cells. An APEX2 tag was fused to the C-terminus of V5-tagged WT TMEM230 and transiently expressed in SH-SY5Y cells, a human neural-like line, with an empty vector serving as a control for non-specific biotinylation. Cells were exposed to a 1-minute pulse of biotin-phenol and hydrogen peroxide which labels proteins within ∼20 nm of the bait, so the resulting list describes a labeling radius around the TMEM230 C-terminus rather than providing a set of direct binding partners (**Fig. 1a**). Biotinylated proteins were captured using streptavidin-Dynabeads and identified by mass spectrometry. Of 4,410 proteins quantified across three replicates per group, 447 proteins reached an adjusted *P*<0.01 with a log2 fold change ≥3 compared to an empty vector control and are referred to as enriched throughout and represent the TMEM230 proximal proteome (**Fig. 1b**; **Supplementary Table 1**). TMEM230 itself is the most strongly enriched protein, as expected, leaving 446 enriched proteins in addition to the bait (**Fig. 1c**). Seventeen of the thirty most enriched proteins could be annotated to endomembrane compartments (**Fig. 1c**). These comprised endosomal and *trans*-Golgi SNAREs (STX6, STX7, STX12, VTI1A and VTI1B), the cargo receptor cation-dependent mannose-6-phosphate receptor (CD-M6PR), the tethering and sorting components COG5, GOPC and SNX3, and the ESCRT-I subunit TSG101. Two other protein classes are highly enriched: small multi-pass residents of secretory and recycling vesicles, including SCAMP3, and membrane-remodeling proteins, including SH3GL1 (Endophilin A2) and SH3GLB1 (Endophilin B1) and the annexins ANXA7 and ANXA11.

**Figure 1.**
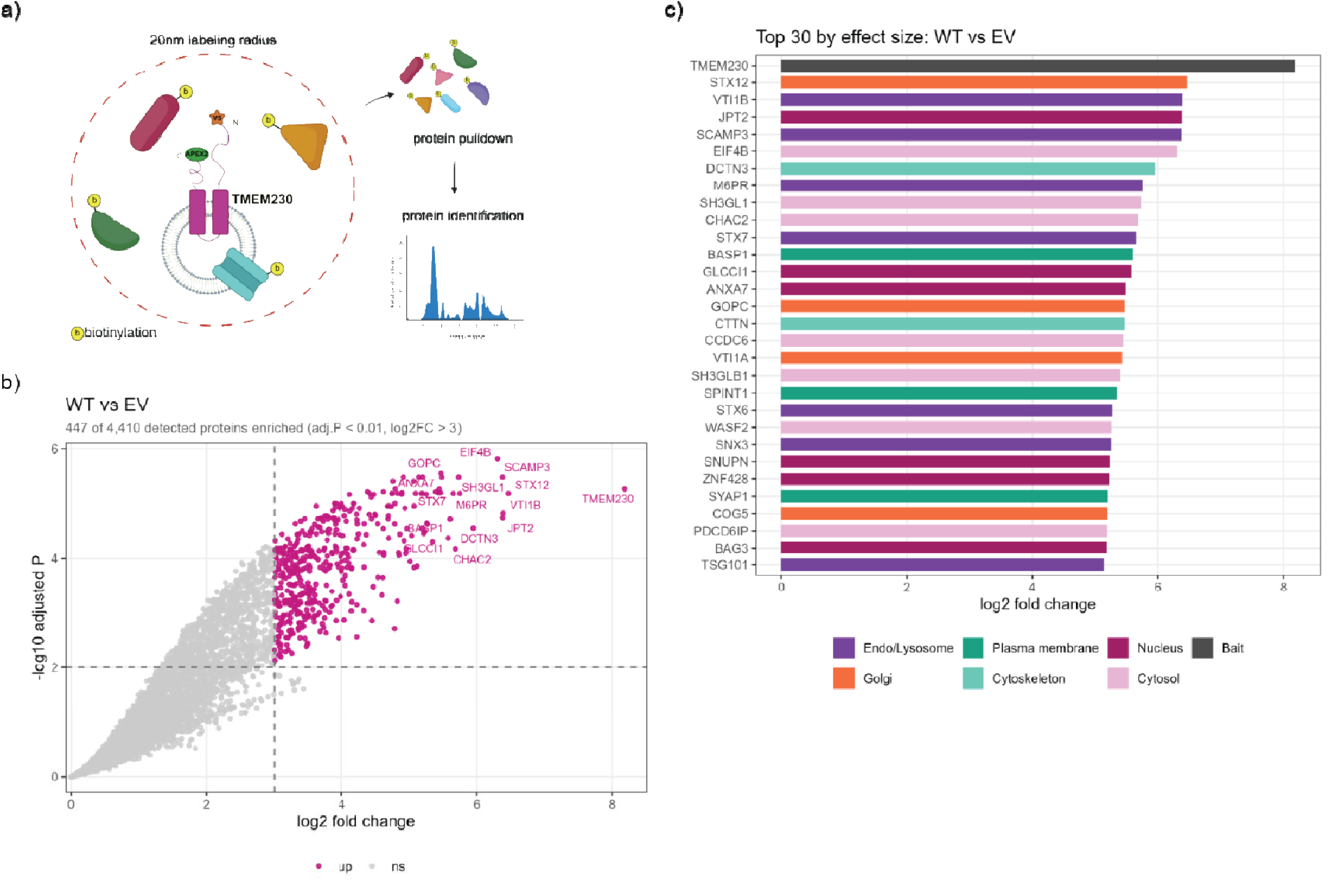
Defining the proximity interactome of TMEM230. **a**) Schematic of the APEX2 proximity labeling approach. APEX2 fused to the C-terminus of TMEM230 biotinylates proteins within approximately 20 nm of the bait on addition of biotin-phenol and H O ; biotinylated proteins were captured on streptavidin beads and identified by mass spectrometry. **b**) Volcano plot of proteins enriched in WT-TMEM230-APEX2 over empty vector (EV) in SH-SY5Y cells (*n* = 3 replicates per group). Dashed lines mark the thresholds applied throughout, adjusted *P*<0.01 and log2FC >3, met by 447 of 4,410 quantified proteins (magenta). The 15 proteins with the largest fold change are labeled; 41 proteins with negative fold change fall outside the plotted axis. **c**) The 30 enriched proteins with the largest fold change, colored by subcellular compartment (COMPARTMENTS database, integrated channel, confidence ≥3) and shown by their highest-confidence assignment. TMEM230 (bait) is shown in black.

We next asked which subcellular compartments were over-represented among the enriched TMEM230 proximal proteome. Compartment assignments were taken from the COMPARTMENTS database, and over-representation was tested by two-sided Fisher’s exact test against the 4,410 proteins detected in the same experiment rather than against the genome, so that background reflects what this cell type expresses and what this preparation recovers. Vesicles, the endolysosomal compartment, the Golgi and the plasma membrane are each significantly over-represented, while nuclear proteins are modestly depleted (**Fig. 2a**). Since proximity labeling captures some abundant bystanders regardless of compartment, we repeated this analysis across fold-change thresholds of 1 to 4 to test whether the compartment signal strengthened or dissolved with stringency, and used the result to set the cutoff applied throughout. Raising the threshold steadily increases enrichment of the vesicle, Golgi and endolysosomal compartments, left cytosolic proteins at the background rate, and further depletes nuclear proteins (**Fig. 2b**). Gene Ontology analysis of the TMEM230 proximal proteome identifies retrograde transport from endosome to Golgi, endosomal transport, and Golgi vesicle transport among “biological processes”; Golgi apparatus subcompartment, trans-Golgi network, and SNARE complex among “cellular components”; and SNAP receptor activity among “molecular functions” (**Fig. 2c**).

**Figure 2.**
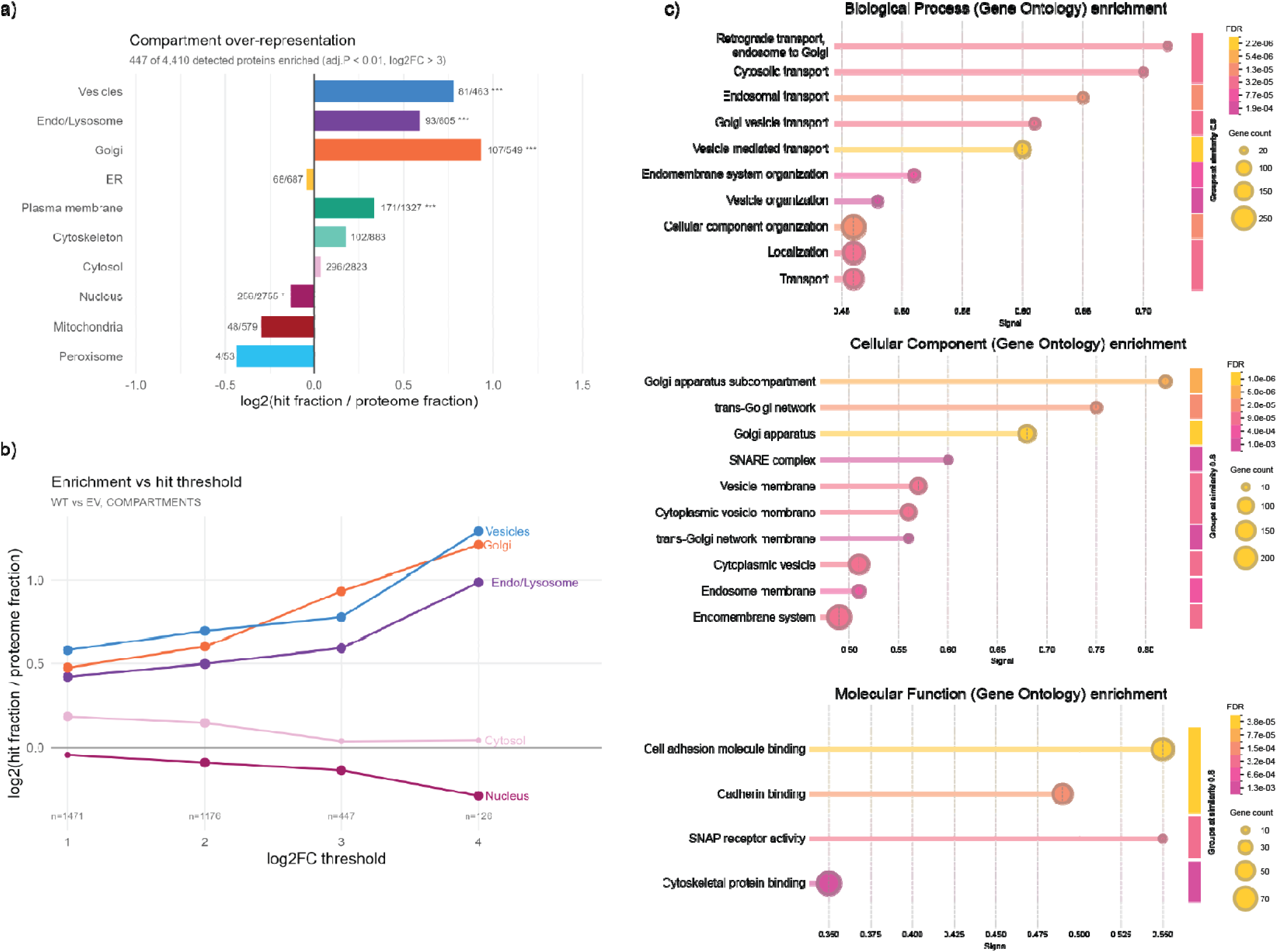
TMEM230 proximal proteins localize to endomembrane compartments. **a**) Compartment over-representation among the 447 enriched TMEM230 proximal proteins relative to the 4,410 proteins detected in the same contrast. Compartments are assigned as in Fig. 1c; membership is non-exclusive, so compartments overlap and do not sum. Bars give log2 of the fraction of enriched proteins in a compartment divided by the corresponding fraction of the detected proteome, so that zero is the background rate. Labels give enriched/detected counts per compartment. Two-sided Fisher’s exact test on binary compartment membership with Benjamini-Hochberg correction across compartments. \**P*<0.05, \*\*\**P*<0.001. **b**) Over-representation as in (**a**), repeated across log2FC thresholds of 1, 2, 3 and 4 (*n* = 1,471, 1,176, 447 and 126 enriched proteins; adjusted *P*<0.01 throughout). Large points indicate adjusted *P*<0.05. **c**) Gene Ontology enrichment among the 447 enriched proteins, with the 4,410 proteins detected in the same contrast as the statistical background (STRING v12.5). Selected terms are shown for biological process, cellular component and molecular function.

Physical interactions among the enriched proteins were retrieved from the STRING physical subnetwork, which excludes purely functional associations, and filtered to high-confidence pairs (combined score ≥ 0.7). The network was then restricted to endolysosomal proteins and those connected to them, and Markov clustering grouped these into several recognizable complexes (**Fig. 3**). The network reveals which subunits are recovered, but not how many are missed. We therefore assembled a panel of Golgi, endosomal and *trans*-Golgi network (TGN) complexes, listed the full canonical composition of each, and recorded which subunits were recovered and which were absent (**Supplementary Table 2**). Recovery is reported below as a fraction of each complex. Within that fraction, subunits fall into two tiers: those clearing the log2 fold-change cutoff of 3, and those reaching adjusted *P*<0.01 without reaching a fold-change of 3. STRING network analysis recovers four complexes in full. All eight core subunits of the Conserved Oligomeric Golgi (COG) complex are significantly enriched, five above the fold-change of 3 and three below it. All four core retromer subunits are significantly enriched, with VPS35 above the cutoff and VPS29, VPS26A, and VPS26B below. ESCRT-0 and the core of ER-endosome contact sites are likewise complete, with HGS and VAPA above the cutoff and STAM, STAM2, and VAPB below. Fifteen of seventeen annotated endosomal and TGN SNAREs are significantly enriched. Thirteen cleared the fold-change cutoff: the syntaxins STX5, STX6, STX7, STX8, STX10, STX12 and STX16, the Qb SNAREs VTI1A and VTI1B, GOSR1, SNAP23, SNAP29 and VAMP8. GOSR2 and VAMP7 are significant but below the cutoff. The SNARE-disassembly factors are recovered on both sides of the fold-change cutoff, NAPG above and NSF and NAPA below. Two SNAREs are quantified without reaching significance, VAMP3 and the TGN-resident VAMP4. Recovery is partial elsewhere. Four of five core FHF subunits were significantly enriched, as were five of seven GGA and AP-1 clathrin adaptors, three of four PI4P kinases, two of three GARP and EARP tethers, five of nine ESCRT-I subunits and four of ten ESCRT-III subunits. Recovery is low for the WASH complex (two of six), ESCRT-II (one of three) and dynactin (two of seven). Counts above and below the fold-change cutoff for every complex are shown in **Supplementary Table 2**.

**Figure 3.**
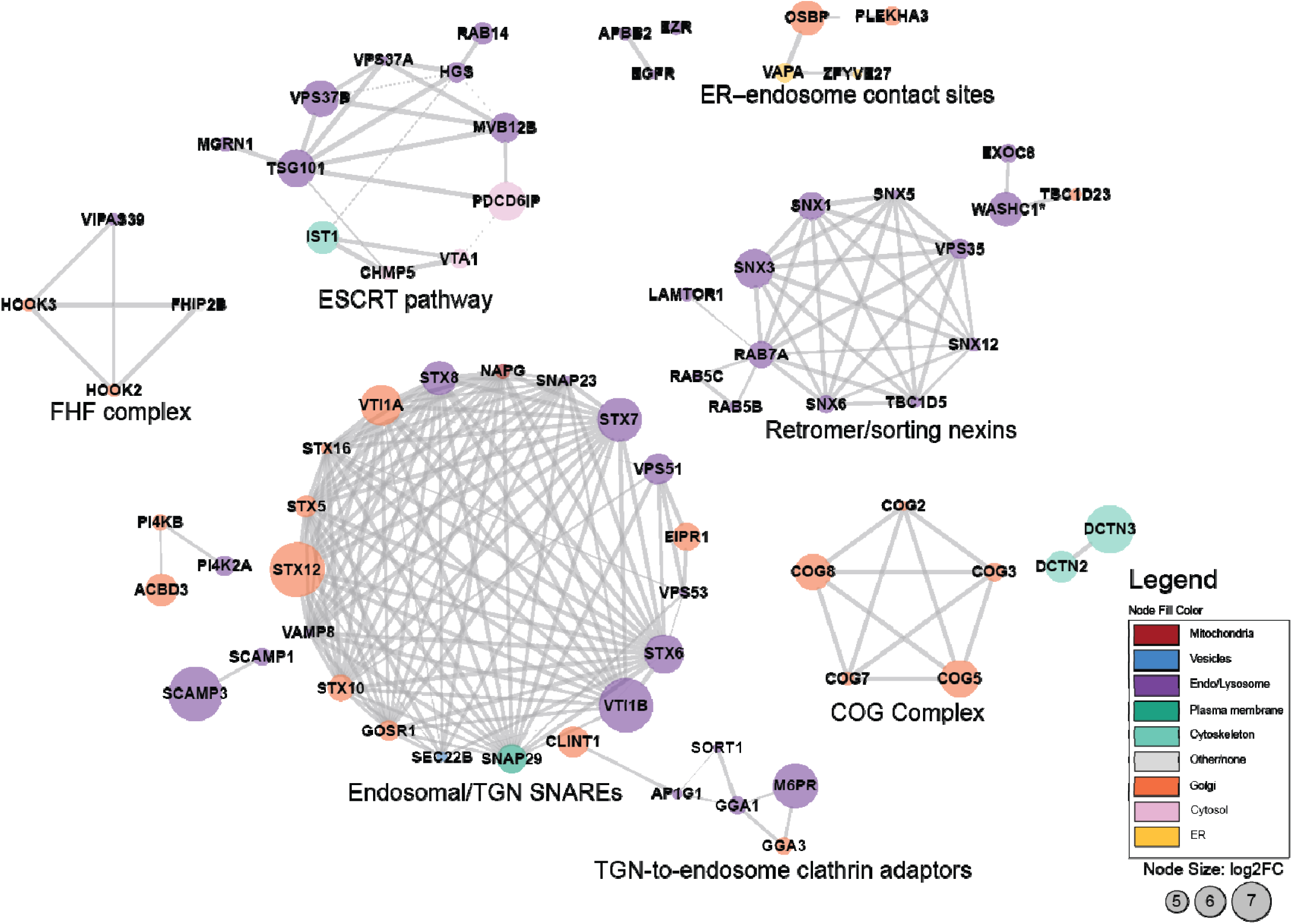
TMEM230 proximal proteins belong to endosomal and *trans*-Golgi trafficking complexes. Physical interaction network of the 447 enriched proteins, restricted to endolysosomal and connected proteins. Edges are STRING v12.5 physical subnetwork interactions at high confidence (score ≥0.7), with edge width indicating confidence score. Node color gives the COMPARTMENTS assignment and node size gives log2 fold change, as indicated. Clusters were identified by MCL clustering (clusterMaker2, inflation 1.8), and selected clusters are annotated by protein complex. Asterisks mark proteins whose peptides are shared with a close paralog, so the gene-level identification is ambiguous. TMEM230 is not shown, as STRING records no high-confidence physical interactions for it.

Among cargo receptors, CD-M6PR is the most enriched with a log2 fold change of 5.75, together with the transferrin receptor TFRC and sortilin-1, whereas the cation-independent receptor IGF2R (CI-M6PR) is quantified without reaching the adjusted *P*<0.01 threshold applied here (log2 fold change 1.90, adjusted *P* = 0.014). Within the retromer, the sorting nexins SNX1, SNX3, SNX5, SNX6 and SNX12 and the Rab7 GAP TBC1D5 are all enriched above the cutoff, and SNX2 is significant but below it (**Supplementary Table 2**). A recent structural survey of human early endosomes, EndoMAP.v1, reported TMEM230 in association with P4-ATPase lipid flippases^33^. These flippases operate as heterodimers of a catalytic α subunit and an obligate β subunit of the CDC50/TMEM30 family, so we scored both. The obligate β subunit TMEM30A is enriched at a log2 fold change of 4.84. No catalytic α subunit is enriched: ATP11B and ATP10B are quantified without reaching significance, at log2 fold changes of 0.47 and 0.21, and ATP11A, ATP11C, ATP8A1 and ATP8A2 are not detected. Neither alternative β subunit, TMEM30B or TMEM30C, are detected (**Supplementary Table 2**).

The interactome was generated with an overexpressed, tagged bait, so we asked independently where endogenous TMEM230 localizes in the same cell type. SH-SY5Y cells were co-stained for endogenous TMEM230 and four markers spanning the route the interactome implicated: GM130 (*cis*-Golgi), TGN46 (*trans*-Golgi network), CI-M6PR, a receptor that cycles between the TGN and endosomes and has been linked to TMEM230 function, and LAMP1 (late endosomes and lysosomes). Colocalization was quantified as Pearson’s correlation coefficients. TMEM230 colocalizes most with the two Golgi markers, with mean coefficients of 0.65 for GM130 and 0.71 for TGN46 (**Supplementary Fig. 1**). Colocalization with CI-M6PR is intermediate at 0.57, and lowest with LAMP1 at 0.21.

### TMEM230 overexpression alters Golgi morphology in SH-SY5Y cells

Since both the proximal proteome and the localization data places TMEM230 at Golgi and endosomal membranes, we next asked whether increasing TMEM230 protein levels alters Golgi architecture. SH-SY5Y cells were transiently transfected with V5-tagged TMEM230 variants (WT, R78L, Wext, PGext) or empty vector and fixed 48 h later for confocal imaging of the *cis*-Golgi marker GM130 and the *trans*-Golgi network marker TGN46 (**Fig. 4a**). The two Golgi markers were scored as separate families so that an effect could be assigned to one face of the stack or shown to span both. Golgi objects were segmented within individually identified cells using an automated CellProfiler pipeline, and three measures were recorded per cell. Total Golgi content was taken as segmented Golgi area divided by the area of a perinuclear region defined by expanding each nucleus by up to 3.25 µm. The number of discrete Golgi objects was counted per cell. The Golgi perimeter-to-area ratio was calculated as total perimeter divided by total area, a shape measure that decreases as elements become larger or smoother and increases as they become smaller or more irregular. Transient transfection leaves a substantial fraction of cells as non-transfected, and we used those cells as an internal control: cells in each well were classified as V5-positive (V5+, TMEM230+) or V5-negative (V5-, TMEM230-) by the presence of a segmented V5 object, and each construct was compared against its own non-transfected neighbors in the same well rather than against a separate control well. Comparing within-well differences removes any factor acting on a whole well, including seeding density, transfection efficiency, staining and/or plate position.

**Figure 4.**
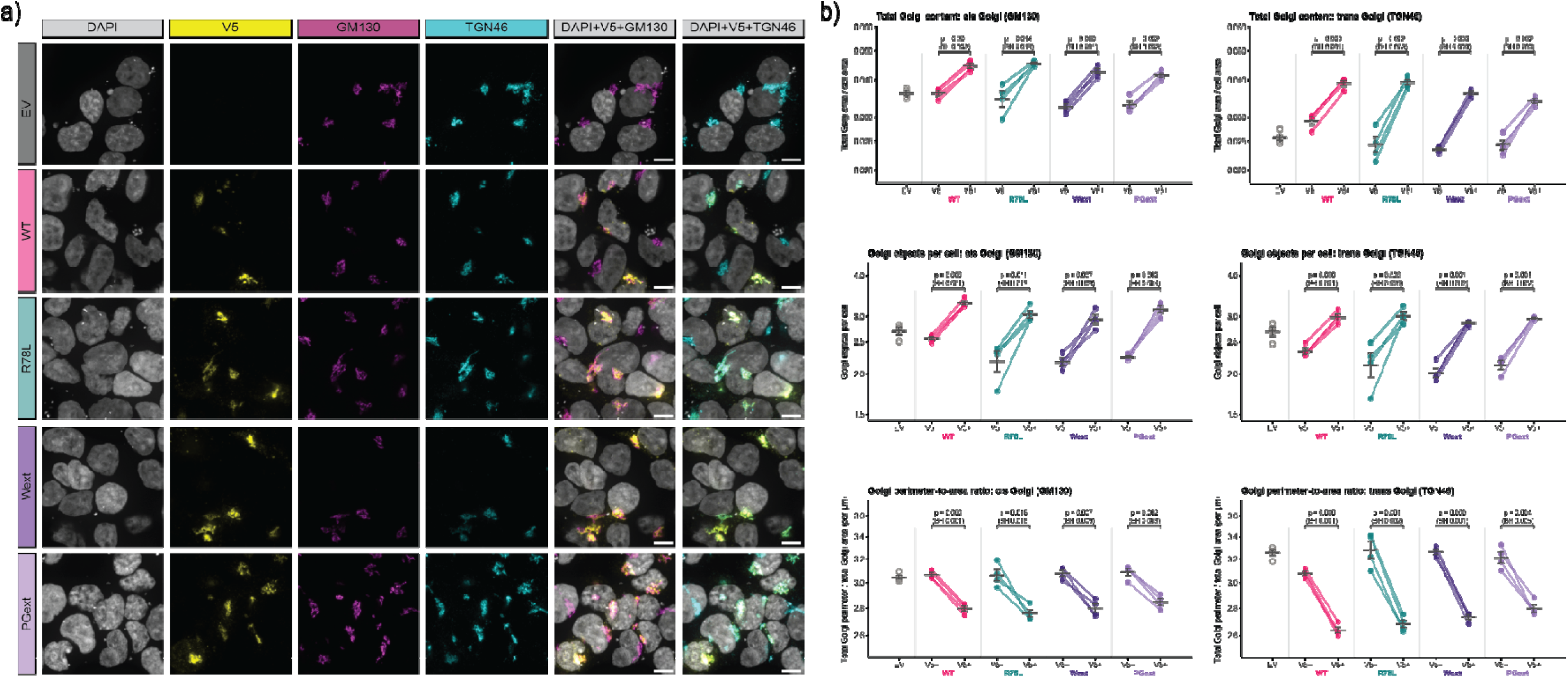
TMEM230 variant overexpression alters Golgi morphology in SH-SY5Y cells. **a**) Representative confocal immunofluorescence images of GM130 (*cis*-Golgi) and TGN46 (*trans*-Golgi network) in SH-SY5Y cells transiently transfected with V5-tagged TMEM230 variants (WT, R78L, Wext or PGext) or empty vector (EV). Scale bar: 10 μm. **b**) GM130-positive and TGN46-positive objects were segmented within individually identified cells in CellProfiler, and cells were classified as V5+ or V5- by the presence of a segmented V5 object. Three measures were quantified per cell and analyzed separately for the *cis* and *trans* compartments. V5+ cells were compared with V5- cells from the same well by paired *t*-test (mean ± SEM, *n* = 4 wells/construct), with Benjamini-Hochberg adjusted values in parentheses. EV-transfected cells carry no V5-tagged construct and are shown for reference only.

All twenty-four within-well comparisons, spanning four TMEM230 vectors, three measures and two distinct Golgi compartments, were significant after Benjamini-Hochberg correction. Total Golgi content and the number of Golgi objects per cell significantly increased, and the Golgi perimeter-to-area ratio significantly decreased, in V5+ cells expressing WT, R78L, Wext and PGext TMEM230 relative to their V5- neighbors, within both the *cis*-Golgi and *trans*-Golgi compartments (**Fig. 4b**). Empty vector wells carry no V5-tagged protein and are shown for reference only. The within-well tests ask whether each TMEM230 variant changes the Golgi, but they do not test whether the pathogenic variants differ from WT. We therefore compared the size of the within-well effects between variants by Welch’s one-way ANOVA on the well-level differences, corrected across the three measures within each Golgi compartment. No *cis*-Golgi measure differed between variants (**Supplementary Fig. 2**). For the *trans*-Golgi network, total Golgi content did differ, and this identified a larger effect of Wext compared to WT (difference -13.2%, 95% CI -16.7% to -9.5%, adjusted *P* = 0.004) (**Supplementary Fig. 3, Supplementary Table 3**). No other pairwise comparison reached significance, and neither Golgi object number nor the perimeter-to-area ratio differed between variants after correction.

### AAV-mediated expression of human TMEM230 variants in the nigrostriatal dopaminergic pathway of adult rats

To determine whether PD-linked TMEM230 variants affect dopaminergic neurons *in vivo*, we generated recombinant AAV2/6 vectors expressing V5-tagged human TMEM230 variants (WT, R78L, Wext or PGext) from a constitutive PGK1 promoter, alongside an empty AAV vector containing only a multiple cloning site sequence (AAV-MCS) as a control. AAV vectors were delivered to the right substantia nigra of adult female Sprague-Dawley rats by a single stereotaxic injection (2 µl virus), and animals were assessed at 12 weeks post-injection (**Fig. 5a**). Since delivery was unilateral, the non-injected hemisphere of each animal serves as a within-animal control, and the histological measures below are expressed relative to it. Before interpreting any phenotype, we first established that the vectors express TMEM230 and reach the compartments of interest. All four TMEM230 variants are detectable by their V5 tag in transfected SH-SY5Y cells, whereas only WT and R78L proteins could be detected using an anti-TMEM230 antibody (**Fig. 5b**). Endogenous TMEM230 is consistently detected across conditions using this anti-TMEM230 antibody (**Fig. 5b**). Therefore, it is likely that the C-terminal Wext and PGext variants interfere with the epitope recognized by this TMEM230 antibody. In injected rats, V5-tagged TMEM230 is detected by Western blotting of injected ventral midbrain extracts from WT and R78L animals and is absent from MCS controls (**Fig. 5c**). V5-tagged TMEM230 variants could also be confirmed in rat brain extracts using an anti-TMEM230 antibody (**Fig. 5c**). Anti-V5 immunoreactivity is confined to the injected substantia nigra region and substantially overlaps with tyrosine hydroxylase (TH)-positive dopaminergic neurons (**Fig. 5d**), and within individual nigral neurons, anti-V5 signal co-localized with both TMEM230 and the *cis*-Golgi marker GM130, placing V5-TMEM230 at the Golgi (**Fig. 5e**).

**Figure 5.**
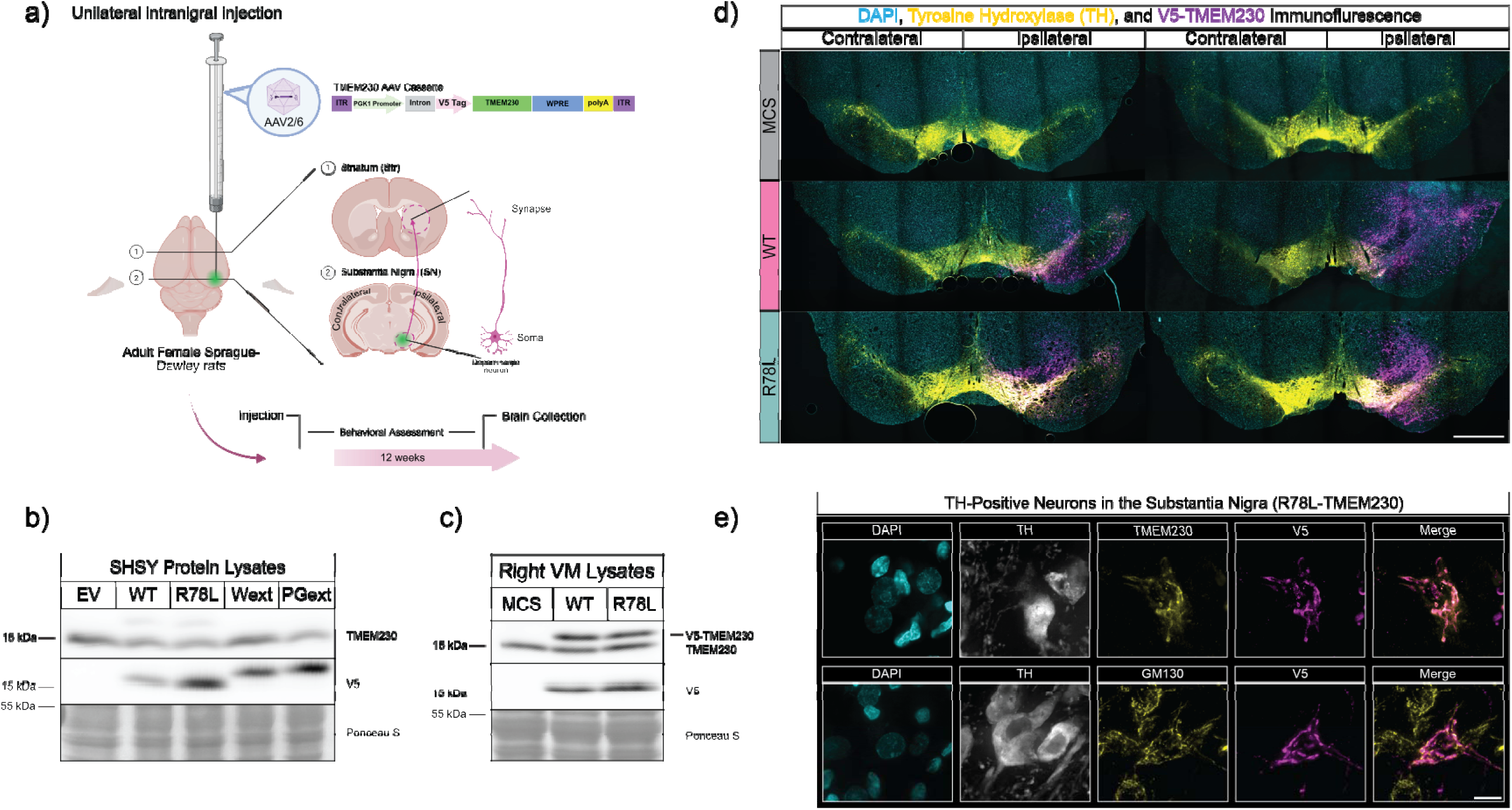
Validation and characterization of AAV2/6-TMEM230 vectors *in vitro* and in the rat nigrostriatal pathway. **a**) Experimental design. Adult female Sprague-Dawley rats received unilateral intranigral injections of AAV2/6 vectors expressing TMEM230 variants (WT, R78L, Wext or PGext) or an MCS control at 2.5 x 10^9^ vg (lower titer cohort) or 1 x 10^10^ vg (higher-titer cohort) and were sacrificed at 12 weeks post-injection. **b**) Western blot analysis of Triton-soluble extracts from SH-SY5Y cells transiently expressing each AAV plasmid. Anti-TMEM230 and anti-V5 antibody signals are detected for all four TMEM230 variants. Note that anti-TMEM230 antibody fails to detect the Wext and PGext variants. **c**) Western blot analysis of Triton-soluble extracts from ventral midbrain of injected rats at 12 weeks. V5-tagged TMEM230 is detected for the WT and R78L proteins using anti-V5 or anti-TMEM230 antibodies and is absent from MCS animals. **d**) Representative immunofluorescence images of the rat substantia nigra at 12 weeks, showing anti-V5 immunoreactivity (magenta) for TMEM230 variants confined to the injected hemisphere and colocalizing with TH-positive dopaminergic neurons (yellow). Scale bar: 1 mm. **e**) High-magnification images of individual TH-positive neurons in the substantia nigra pars compacta, showing co-localization of anti-V5 signal (V5-TMEM230-R78L) with TMEM230 or *cis*-Golgi marker GM130 antibodies. Scale bar: 10 μm.

Since overexpression phenotypes depend on dose, we used two cohorts at escalating titer rather than a single dose. A lower-titer cohort received all five vectors unilaterally at 2.5 x 10^9^ viral genomes and was assessed at 12 weeks. Transduction is characterized in two ways that can diverge: the proportion of the SNpc covered by V5-TMEM230 signal, which reports how many neurons were targeted, and the mean integrated V5-TMEM230 signal per V5-positive neuron, which reports how much protein each vector expresses. Anti-V5 immunoreactivity spans the rostrocaudal extent of the substantia nigra for every vector and is also detected in the ipsilateral striatum (**Supplementary Figs. 4 and 6**). Wext and PGext variants produce significantly less V5 signal than WT TMEM230 at identical titers, both as spatial coverage of the SNpc and as expression per transduced neuron, whereas R78L is indistinguishable from WT (**Supplementary Figs. 5a and 7b**). At this lower titer, no TMEM230 variant produces loss of striatal dopaminergic fibers or nigral neurons, and no change is detected in neuropathological markers or motor function (**Supplementary Figs. 6-9**). As any comparison of toxicity between variants assumes comparable expression, Wext and PGext could not be compared directly to WT and R78L TMEM230. The second cohort therefore used a four-fold higher titer and was restricted to WT and R78L TMEM230.

### Wild-type TMEM230 induces nigrostriatal dopaminergic neurodegeneration at greater levels than the R78L variant

AAV-TMEM230 (WT or R78L) or empty AAV-MCS vectors were unilaterally delivered to the substantia nigra at 1 x 10^10^ viral genomes, a four-fold increase over the lower-titer cohort, and animals were assessed at 12 weeks. The levels of WT and R78L TMEM230 proteins in the striatum (**Fig. 6a**) and substantia nigra (**Fig. 7a-b**) were equivalent based upon anti-V5 immunohistochemistry. Striatal TH-positive fiber density was measured by optical density and nigral TH-positive neuron number by unbiased stereology using the optical fractionator probe, with both expressed as percent loss in the injected relative to the non-injected hemisphere (**Figs. 6-7**). Total Nissl-positive neurons were counted alongside TH-positive neurons in the same sections, as a reduction in TH immunoreactivity on its own can reflect a loss of dopaminergic phenotype rather than neuronal loss. Both WT and R78L TMEM230 significantly reduce striatal TH-positive fiber density relative to MCS, with the WT protein inducing markedly greater nerve terminal loss than the R78L variant (**Fig. 6b**). In the SNpc, WT TMEM230 expression significantly and robustly induces TH-positive dopaminergic neuronal loss relative to MCS, with a parallel loss of Nissl-positive neurons confirming neurodegeneration (**Fig. 7c-d**). R78L TMEM230 induces an intermediate loss of neurons compared to WT protein, but that is not significant relative to MCS or WT TMEM230 (**Fig. 7c-d**). Our data demonstrate that WT TMEM230 induces nigrostriatal dopaminergic pathway degeneration to a greater extent than the PD-linked R78L variant.

**Figure 6.**
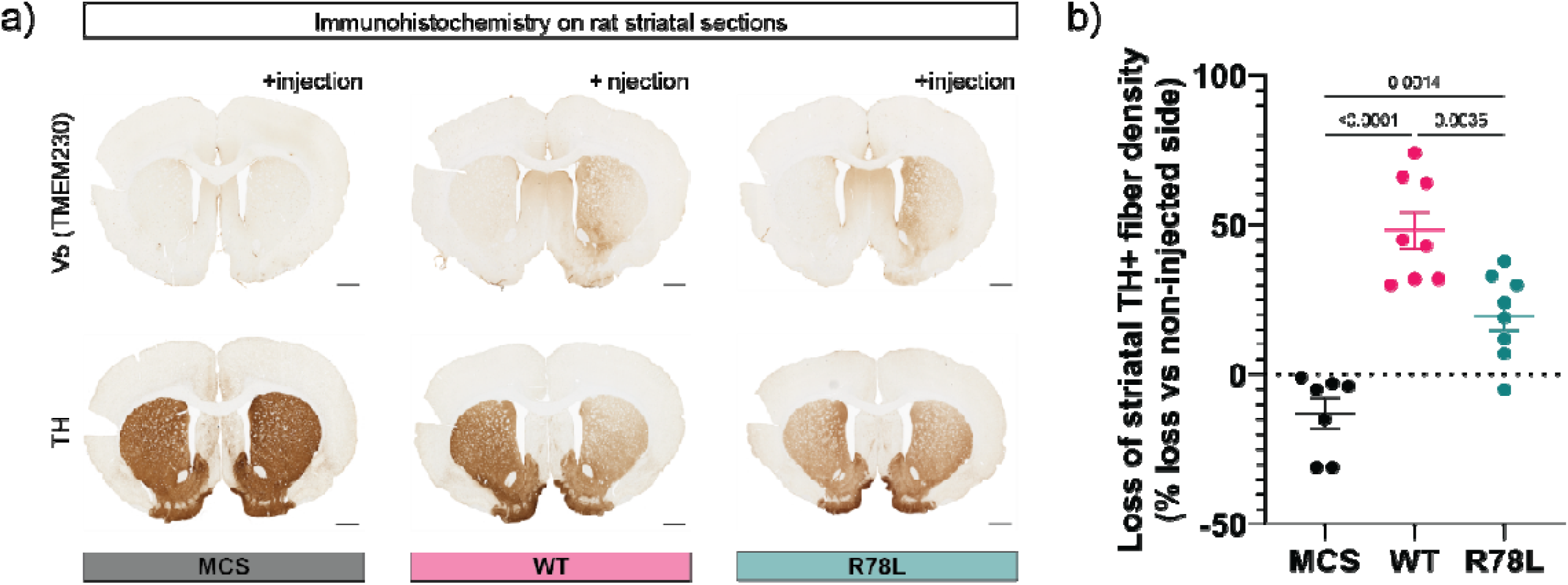
WT and R78L TMEM230 induce striatal dopaminergic denervation. **a**) Representative images of striatal sections subjected to DAB immunohistochemistry with anti-V5 (V5-TMEM230) and anti-TH antibodies at 12 weeks after unilateral intranigral injection of AAV vectors (MCS, WT or R78L TMEM230; 1 x 10^10^ vg). Scale bar: 1 mm. **b**) Quantitation of striatal TH-positive fibers by optical density, expressed as percent loss in the injected relative to the non-injected hemisphere, so that higher values indicate greater dopaminergic denervation. Mean ± SEM (*n* = 7-9 rats/vector). *P* values are indicated for pairwise comparisons by one-way ANOVA with Tukey’s multiple comparisons test. WT and R78L TMEM230 induce a significant loss of striatal TH+ nerve terminals compared to MCS.

**Figure 7.**
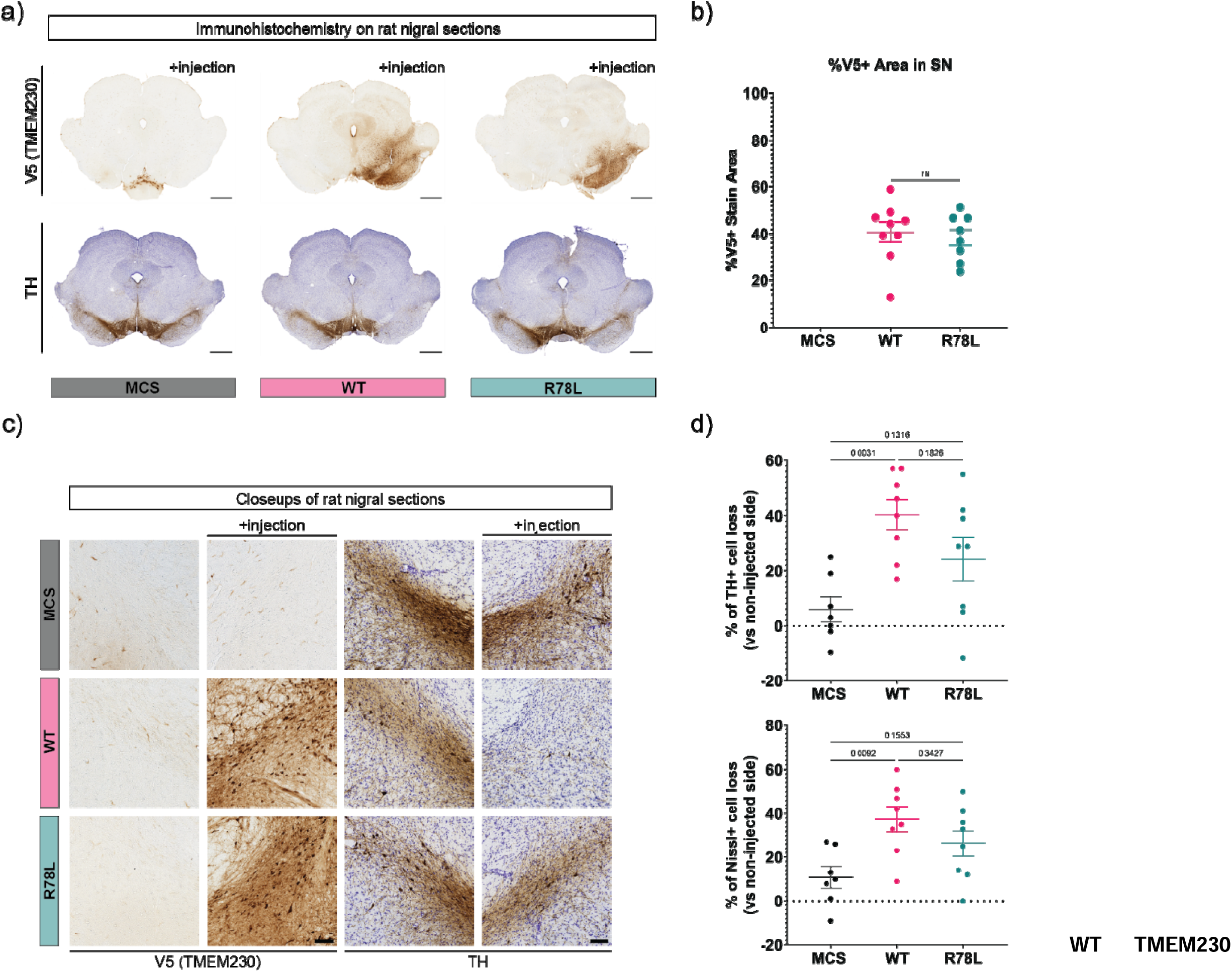
WT TMEM230 induces nigral dopaminergic neurodegeneration. **a**) Nigral sections subjected to DAB immunohistochemistry with anti-V5 (V5-TMEM230) and anti-TH antibodies at 12 weeks after unilateral intranigral injection of AAV vectors (MCS, WT or R78L TMEM230; 1 x 10^10^ vg). Scale bar: 1 mm. **b**) Graph indicating percent V5-positive area in the ipsilateral substantia nigra. Mean ± SEM, *n* = 8-10 rats/vector. MCS animals do not express a V5-tagged construct and are shown for reference only. n.s., non-significant by Student’s *t*-test, as indicated. **c**) High-magnification images of anti-V5 and anti-TH immunohistochemistry in the substantia nigra pars compacta of the injected and non-injected hemispheres. Scale bar: 50 µm. **d**) Unbiased stereological estimates of nigral TH-positive dopaminergic and total Nissl-positive neuron number, expressed as percent loss in the injected relative to the non-injected nigra. Mean ± SEM, *n* = 7-9 rats/vector. *P* values are indicated for pairwise comparisons by one-way ANOVA with Tukey’s multiple comparisons test. WT TMEM230 induces a significant loss of TH+ and Nissl+ nigral neurons compared to MCS.

We next asked whether degeneration was accompanied by reactive gliosis and protein aggregation that is often observed in PD models. Iba1-positive microglia, GFAP-positive astrocytes, total α-synuclein, phospho-Ser129-α-synuclein and phosphorylated tau (AT8) levels were quantified in the SNpc using Halo analysis as the percent change in the ipsilateral relative to the contralateral hemisphere. Iba1-positive area and total α-synuclein optical density are unaltered in WT and R78L variants relative to MCS (**Fig. 8**). GFAP-positive area is significantly increased by the R78L variant relative to MCS, while WT protein does not differ from MCS (**Fig. 8**). Phospho-Ser129-α-synuclein and phosphorylated tau are imaged but not quantified, as no specific immunostaining is detectable in either hemisphere for any group (**Fig. 8a**). These data indicate that expression of TMEM230 variants have only modest effects on neuroinflammation and fail to induce protein aggregation.

**Figure 8.**
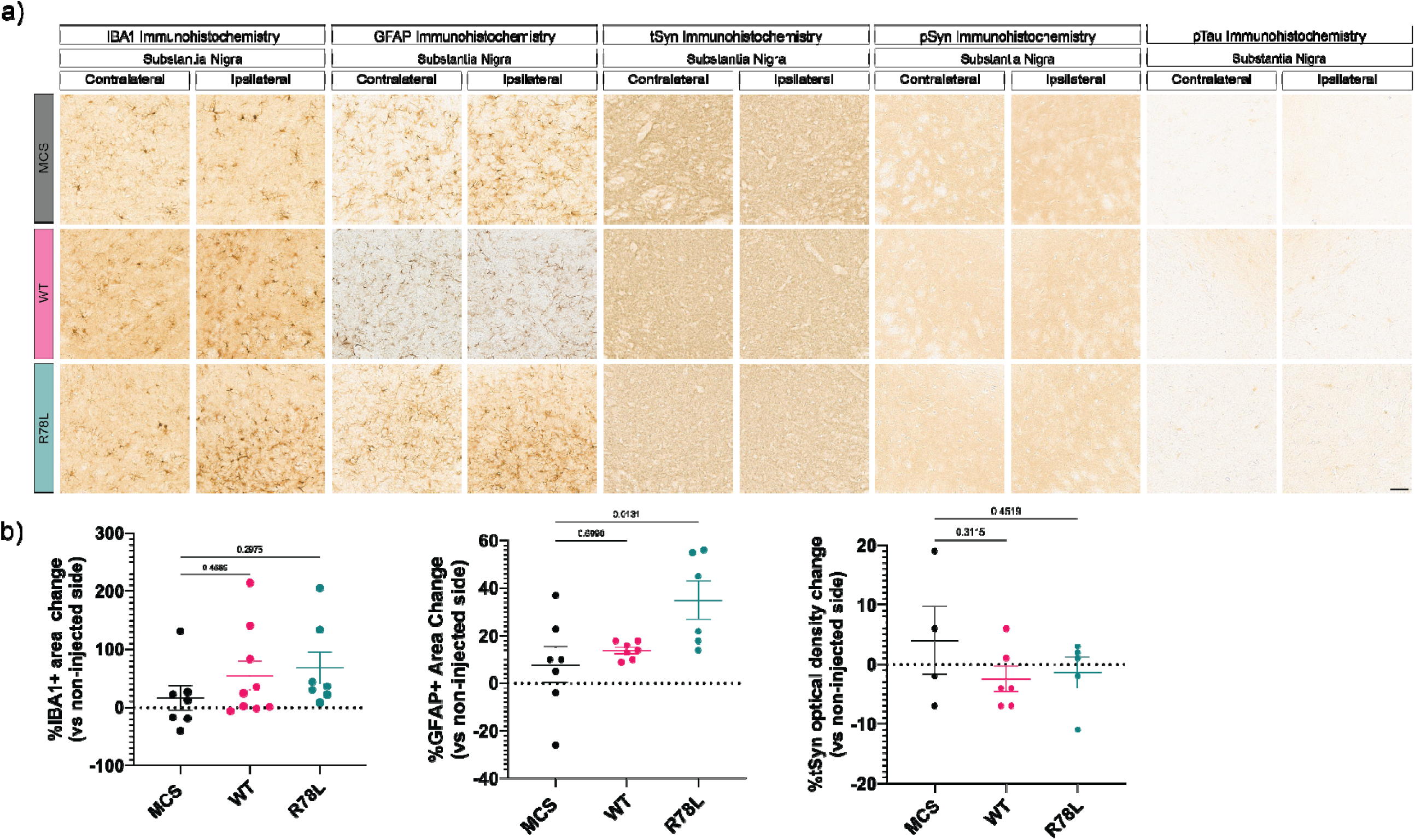
Expression of TMEM230 variants induces limited neuropathological alterations in the rat substantia nigra. **a**) Representative images of Iba1 (microglia), GFAP (astrocytes), total α-synuclein (tSyn), phospho-Ser129-α-synuclein (pSyn), and phosphorylated-tau (pTau, AT8) immunostaining in the substantia nigra pars compacta at 12 weeks post-injection of AAV vectors (MCS, WT or R78L TMEM230). Scale bar: 100 μm. **b**) Digital pathology quantification of each marker in the substantia nigra pars compacta, expressed as the percent change in the ipsilateral relative to the contralateral hemisphere. Iba1 and GFAP are reported as percent stain-positive area and total α-synuclein as average optical density. pSyn and pTau were imaged but not quantified, as no positive immunostaining was detected in either hemisphere for any group. Mean ± SEM, *n* = 5-8 rats/vector; animals with insufficient sections for analysis were excluded. *P* values are indicated for pairwise comparisons by one-way ANOVA with Dunnett’s post-hoc correction. Only R78L TMEM230 induces a significant increase in GFAP-positive area compared to MCS.

### Wild-type TMEM230 alters Golgi morphology in nigral dopaminergic neurons

We next asked whether the Golgi remodeling observed in cultured cells also occurs in nigral dopaminergic neurons *in vivo*. Golgi morphology (GM130-positive) was measured in TH-positive nigral neurons from the high-titer AAV cohort using the same within-unit design applied in culture, where V5-TMEM230-positive neurons are compared with V5-negative neurons in the ipsilateral hemisphere of each animal (**Fig. 9a**). Soma area was quantified as a fourth measure, to establish that any change in Golgi content did not simply reflect a change in cell size. WT TMEM230 neurons exhibit significantly increased total Golgi content and Golgi objects, and reduced Golgi perimeter-to-area ratio than V5-negative control neurons, and all three measures survive correction (**Fig. 9b**). R78L TMEM230 neurons are not significantly different from their neighboring V5-negative neurons on any of these measures after correction, and soma area is unchanged with both variants (**Fig. 9b**). No between-construct comparisons (WT vs R78L TMEM230) survived correction. The largest is the perimeter-to-area ratio with WT > R78L by -7.4% (95% CI -13.5% to -0.9%, unadjusted *P* = 0.033, adjusted *P* = 0.131), below the 11.3% this design could resolve at 80% power (**Supplementary Fig. 10**; **Supplementary Table 3**). In the low-titer AAV cohort expressing four TMEM230 variants, only the R78L and Wext variants contained sufficient neurons in both V5+ and V5- classes to be tested. In V5-positive neurons, the Wext variant shows a significant reduction in the Golgi perimeter-to-area ratio after correction, whereas the R78L variant reveals a small but significant increase in soma area, relative to neighboring V5-negative neurons (**Supplementary Figs. 11 and 12**). These data demonstrate that WT TMEM230 expression alters Golgi morphology in dopaminergic neurons *in vivo*, with milder effects induced by the PD-linked R78L variant.

**Figure 9.**
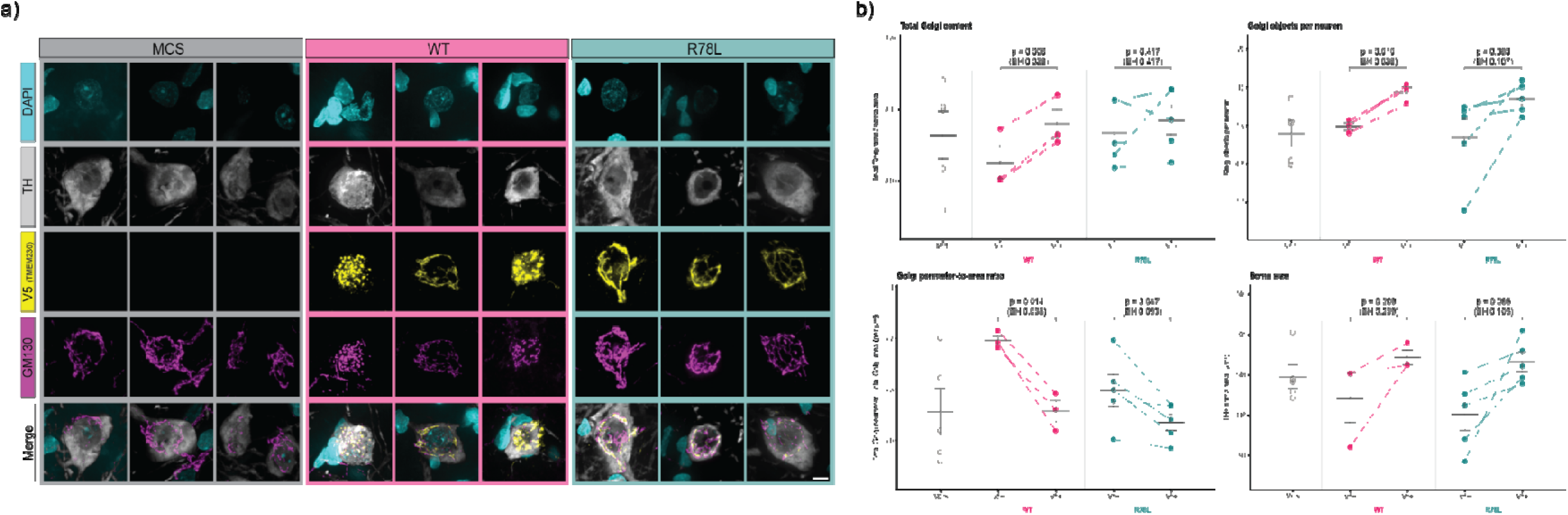
WT TMEM230 expression alters Golgi complex morphology in nigral dopaminergic neurons. **a**) Representative confocal images of GM130-positive Golgi morphology in TH-positive (and V5-positive) dopaminergic neurons of the rat substantia nigra pars compacta at 12 weeks post-injection of AAV vectors (MCS, WT or R78L TMEM230). Scale bar: 5 μm. **b**) GM130-positive Golgi objects were segmented within individually identified TH-positive neuronal cell bodies in CellProfiler, and neurons were classified as V5+ or V5- by the presence of a segmented V5 object. Four measures were quantified per neuron (Golgi content, objects per neuron, perimeter-to-area ratio, and TH+ soma size). Neurons were averaged within animal within V5 class, and V5+ neurons were compared with V5- neurons from the same animal by paired *t*-test. *P* values are indicated between V5+ and V5- neurons for each vector, with Benjamini-Hochberg adjusted values in parentheses. Mean ± SEM, MCS *n* = 5 animals, WT *n* = 3 animals, R78L *n* = 5. Each point is one animal mean, with lines joining V5- to V5+ means from the same animal.

### TMEM230 variants do not induce motor phenotypes in rats after 12 weeks

Finally, we asked whether these nigrostriatal pathway degenerative changes were accompanied by motor impairments. Motor function was assessed by CatWalk digital gait analysis in both cohorts, which records paw placement and timing during free locomotion, together with the cylinder test to monitor forelimb use asymmetry in the low-titer AAV cohort, and the elevated body swing test in the high-titer AAV cohort. No overt motor phenotype emerges in either cohort at 12 weeks. CatWalk gait analysis indicates no differences in average speed, cadence, or base of support for any TMEM230 variant relative to MCS, with no individual paw parameter altered in any group (**Fig. 10a-b** and **Supplementary Fig. 9a-b**). Neither asymmetric test detects a side bias: forelimb use is symmetric for each vector in the low-titer cohort (**Supplementary Fig. 9c**), and no vector shows a body swing preference in the high-titer cohort (**Fig. 10c**). Body weight rises comparably across all vectors in both cohorts over the 12-week period (**Fig. 10d** and **Supplementary Fig. 9d**). These data suggest that nigrostriatal degeneration induced by TMEM230 variants in adult rats is not sufficient to induce motor deficits.

**Figure 10.**
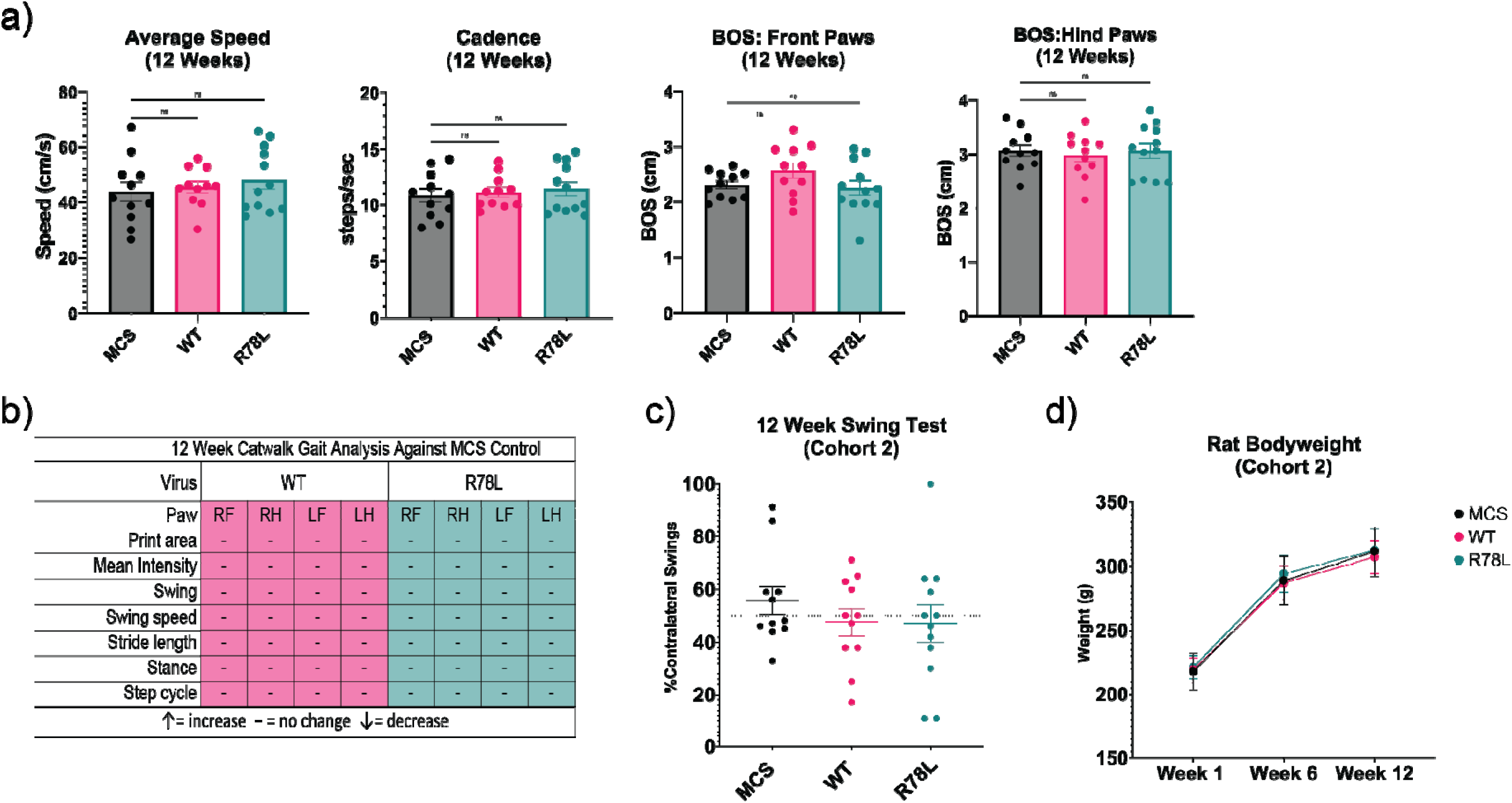
High-titer AAV-TMEM230 expression does not induce motor deficits or gait alterations in rats. **a**) CatWalk digital gait analysis of the high-titer cohort at 12 weeks post-injection of AAV (MCS, WT or R78L TMEM230): average speed, cadence (steps/second) and base of support (BOS, the distance in cm between parallel forelimb and hindlimb paws). Mean ± SEM, *n* = 11-12 rats/vector. n.s., non-significant compared to MCS as indicated, by one-way ANOVA with Dunnett’s post-hoc correction. **b**) Individual paw CatWalk gait parameters at 12 weeks compared to AAV-MCS rats. RF, Right forward; RH, right hind; LF, left forward; LH, left hind. No parameter differed from MCS control. **c**) Elevated body swing test indicating percent contralateral swings. Mean ± SEM, *n* = 11-12 rats/vector. n.s., non-significant compared to MCS. **d**) Body weight (grams) monitored over 12 weeks. Mean ± SEM, *n* = 11-12 rats/vector. n.s., non-significant compared to MCS.

## Discussion

This study provides the first proximity interactome of TMEM230 in human neural cells and the first mammalian model expressing PD-linked *TMEM230* variants in the nigrostriatal pathway. The interactome places TMEM230 among the machinery that sorts and fuses vesicles between the Golgi and endosomes. Increasing TMEM230 levels remodels the Golgi complex in a cell autonomous manner, in cultured cells and in nigral dopaminergic neurons, and induces nigrostriatal dopaminergic degeneration. The PD-linked R78L variant produced a more modest phenotype than WT TMEM230 expressed at equivalent levels, which tends to support a partial loss-of-function mechanism.

### Subcellular context of the TMEM230 proximity interactome

A protein resident at a membrane would be expected to recover whole complexes rather than scattered members. Proximity labeling recovered several complexes of the endolysosomal system completely or mostly, including COG, the retromer core, ESCRT-0, and most endosomal and TGN SNAREs, which places TMEM230 at the membranes where these complexes operate rather than as a transient visitor. The function of these complexes indicates the membranes involved. COG tethers retrograde intra-Golgi vesicles and is required to maintain the Golgi ribbon^34^, and the recovered SNAREs assemble into two compartment-specific complexes: STX7, STX8, VTI1B and VAMP8, which drive late endosome to lysosome fusion, and STX16, VTI1A and STX10, which deliver cargo retrogradely from endosomes to the TGN. Alongside these proteins we also recovered the GGA and AP-1 clathrin adaptors that select cargo for TGN export, the retromer and its sorting nexins, and the ESCRT machinery that forms intraluminal vesicles. Taken together, these proteins describe a single route, running from cargo selection at the TGN through endosomal sorting to lysosomal delivery and back.

Our findings add to existing data on the cellular function of TMEM230. Kim and colleagues found that TMEM230 is required for retromer sorting and for secretion of Golgi-derived lysosomal hydrolases, and that its depletion impairs CI-M6PR trafficking^23^. We recovered the retromer core in full, together with the sorting nexins that recruit retromer to endosomal membranes, placing TMEM230 proximal to the retromer coat itself and not only to the pathway it functions within. The two M6PRs behaved differently: CD-M6PR was among the most strongly enriched proteins in the TMEM230 dataset, whereas CI-M6PR was not enriched, even though it is the receptor whose trafficking is reported to depend on TMEM230. By confocal imaging, endogenous TMEM230 showed intermediate colocalization with CI-M6PR, greater than the lysosomal marker LAMP1 but lower than either Golgi marker. Where imaging and proteomic experiments can be compared directly, they tend to agree: TGN46 was enriched in the interactome and colocalized with the highest correlation coefficient, whereas LAMP1 was detected without enrichment and showed the lowest. Together, these data could suggest that TMEM230 occupies a sorting step through which both receptors pass but sits in closer proximity to CD-M6PR than to CI-M6PR at steady-state.

We also recovered TMEM30A, the obligate β subunit of P4-ATPase flippases, and a partner reported for TMEM230 in the EndoMAP interactome. Recovering TMEM30A in an independent system, cell type, and assay provides further support for this interaction. However, no P4-ATPase α subunit was enriched (ATP8A1 and ATP8A2 were not detected, ATP11B was detected but not enriched), and neither alternative β subunit, TMEM30B or TMEM30C, was detected. ATP11C was among the subunits not detected, which is worth noting given the inhibitory relationship with TMEM230 discussed below; however, ATP11C is also absent from the TMEM230 partners reported in EndoMAP, so our failure to detect it is consistent with that dataset. Whether these absences reflect the abundance of these proteins in SH-SY5Y cells, the predominant Golgi localization of TMEM230 relative to the plasma membrane residence of several of these pumps, or a genuine lack of interaction, cannot be resolved from these data. Other absences from the proximity interactome are informative. We found no synaptic vesicle markers. Undifferentiated SH-SY5Y cells carry few synaptic vesicles, so our data neither support nor exclude the synaptic vesicle localization reported by Deng and colleagues. Only two of six WASH complex core subunits were recovered. WASH recruitment is the interaction most clearly disrupted by the PD-linked D620N mutation in *VPS35*^35^, so TMEM230 localizes with the retromer but not with WASH-positive retromer subcomplexes affected by *VPS35* mutations. What TMEM230 does at these specific membranes remains undefined. The size and topology of TMEM230, with two transmembrane helices with short cytosolic tails, are not typical of a tether or coat, and it lacks the extended coiled-coil SNARE motif that would make it a fusion protein in its own right. Alongside the SNAREs, we recovered three SCAMP family members and synaptogyrin-2, which are also small multi-pass residents of secretory and endosomal vesicles. TMEM230 may therefore sort with these vesicles and act alongside the fusion machinery, as a member of another complex or as an accessory factor.

### Effects of TMEM230 expression on Golgi morphology

Golgin-84 and the COG complex maintain the integrity of the Golgi ribbon, and disrupting either protein induces fragmentation^34^. Altering the levels of proteins among this machinery could therefore disturb Golgi organization. In SH-SY5Y cells, overexpressing TMEM230 increased total Golgi content and the number of discrete Golgi objects and lowered the perimeter-to-area ratio, at both the *cis*-Golgi and the *trans*-Golgi network, and it did so for the wild-type protein and all three PD variants. The concurrent rise in Golgi content and object number, together with a fall rather than a rise in the perimeter-to-area ratio, indicates that the Golgi is expanding and dispersing into more, smoother elements rather than breaking into smaller, irregular pieces. We observe similar Golgi changes in nigral dopaminergic neurons expressing wild-type TMEM230. This pattern could be explained by impaired budding of vesicles from the Golgi membrane. P4-ATPase flippases generate the transbilayer lipid asymmetry from which budding vesicles draw their curvature and their cytosolic negative charge^36^. A protein that restrains flippase activity would therefore be expected to slow budding and allow membranes to accumulate in the donor compartment, and TMEM230 appears to act in this direction. It is proximal to the flippase β subunit TMEM30A in our data, and co-expression of wild-type TMEM230 reduces ATP11C mediated phosphatidylserine uptake in a cell-based translocation assay, identifying it as an inhibitory modulator rather than a positive cofactor^37^. We hypothesize as a model to be tested in future, that increasing TMEM230 levels suppresses flippase activity at Golgi and endosomal membranes, lowers the curvature available for vesicle formation, and this produces the Golgi membrane accumulation and dispersal that we observe. In this model, a loss-of-function TMEM230 variant that inhibits flippases to a lesser degree would correspondingly remodel the Golgi to a lesser extent, which is consistent with the milder effects of the PD-linked R78L variant.

### Dose-dependence and expression-matched comparison in vivo

The two C-terminal extension variants (121Wext and 121PGext) were detected at lower levels than wild-type TMEM230 in the low-titer AAV cohort, based upon spatial coverage in the substantia nigra and protein levels per transduced neuron. This is most likely due to reduced protein stability of these variants, since a previous cell-based study reported reduced stability for pathogenic TMEM230 variants, including PGext^38^. That study also reported reduced stability for the R78L protein, which we did not observe. It is possible that the protein turnover of TMEM230 variants is cell type-selective, with post-mitotic neurons in the rat brain revealing differences with prior studies in cell lines. Our data suggest that both Wext and PGext variants decrease the protein stability of TMEM230 in neurons *in vivo*. As such, Wext and PGext could not be compared with wild-type TMEM230 at equivalent steady-state levels, and both were subsequently excluded from the high-titer AAV cohort. Aside from revealing differences in steady-state protein levels, the low-titer AAV cohort provides additional insight into TMEM230 variants. The absence of a phenotype at that viral titer, despite transgene expression throughout the nigra, indicates that the degeneration seen with high-titer AAV delivery is dependent on transgene dosage rather than as a non-specific consequence of viral delivery or expressing transmembrane proteins in dopaminergic neurons. This is supported by our prior work in the same system: AAV2/6-mediated overexpression of wild-type ATP13A2, a multi-pass endolysosomal transmembrane protein, is well tolerated in rat nigral dopaminergic neurons at a titer of 1.4 x 10^10^ viral genomes, higher than that used here, producing a negligible effect on the number of TH-positive neurons^39^. Notably, in this previous study, an ATPase-deficient ATP13A2 variant did induce nigral dopaminergic neuronal loss at an equivalent viral titer, indicating that membrane protein occupancy or burden alone is not sufficient for degeneration and that phenotypes depend on the specific protein and variant being expressed.

At the higher-titer of AAV, where wild-type and R78L TMEM230 were matched for protein levels, both proteins induced degeneration. The parallel reduction of TH-positive and Nissl-positive neuronal counts in the WT group confirms neuronal loss rather than a loss of TH phenotype. The R78L variant produced a more modest phenotype than wild-type TMEM230 on all degenerative endpoints, although only the difference in striatal dopaminergic innervation reached significance. One interpretation of these data is that neurotoxicity in this model correlates with TMEM230 activity or function, and a pathogenic variant with reduced activity would induce less neuronal damage. Since TMEM230 activity is reported to be inhibitory, reduced function would result in weaker suppression of flippase activity, but not reduced lipid transport. Our data suggest that R78L may act via a partial loss-of-function rather than toxic gain-of-function mechanism, distinct from the usual prediction based on an autosomal dominant inheritance pattern. This idea is based on an untested assumption as neither wild-type TMEM230 or PD-linked variants were assayed for flippase activity in cells or *in vivo*. The more moderate phenotype of R78L is also compatible with altered subcellular localization, a shift in interaction partners, and/or with lower neuronal protein levels than detected based on the anti-V5 signal. Distinguishing between these possibilities will require direct activity assays.

Of note, *TMEM230* deletion does not produce an opposite effect to overexpression. Germline *TMEM230* knockout rats do not exhibit neurodegenerative phenotypes^27^. Overexpression models the consequences of excess activity, whereas a constitutive null removes that activity altogether and may even encourage developmental compensation. Importantly, the AAV-mediated expression of TMEM230 in adult rats would not allow developmental compensation. Both approaches ask different questions, and a protein whose overexpression is neurotoxic in proportion to its activity would not necessarily cause degeneration when deleted. If the normal role of TMEM230 is to restrain flippase activity, its deletion would release that inhibition, a change more readily buffered during development than a toxic gain-of-function. Germline nulls of well-established recessive PD genes mostly fail to develop degenerative phenotypes in rodents^40^, and null phenotypes for the same PD gene can often differ between rat and mouse^41,42^. Loss-of-function phenotypes in *TMEM230* as a mechanism for PD-linked variants therefore remain to be explored.

### Dopaminergic degeneration in the absence of other neuropathology

The degeneration we observed in rats expressing WT TMEM230 was not accompanied by neuroinflammation or protein pathology. The only significant change across the glial and proteinopathy markers examined was a modest increase in GFAP-positive area for the R78L variant, which did not track with neurodegeneration, since dopaminergic neuronal loss was more robust for the WT protein. Dopaminergic neurons can therefore be lost in this model without evidence for the accumulation of protein pathology. This is seen in other endolysosomal PD gene models, for example, viral expression of D620N VPS35 induces nigral dopaminergic loss in the absence of obvious α-synuclein pathology^43^. Degeneration driven by trafficking dysfunction may not need to proceed by inducing a synucleinopathy, although the single 12-week endpoint leaves open whether pathology could emerge later. The absence of protein aggregates does not preclude a role for soluble oligomers for α-synuclein or tau, and future studies could explore whether TMEM230-induced degeneration is altered by *SNCA* or *MAPT* deletion. The absence of motor phenotypes in either cohort is consistent with the extent of dopaminergic neuronal loss we observed, which is below the threshold generally required for motor signs.

## Limitations

Viral-mediated overexpression carries well-known limitations. Wild-type TMEM230 is not the disease state, and neither construct adequately reproduces the human heterozygous genotype. We did not include a dosage-matched inert membrane protein, relying instead on the use of an empty AAV vector and the published ATP13A2 comparison mentioned above. All measurements are derived from a single 12-week timepoint, so it is not known whether the nigral lesion progresses or whether neuropathology emerges at a later time. Equivalent expression levels allow the direct comparison of wild-type and R78L TMEM230, but detecting small differences in nigral cell counts would require larger cohorts, and it was not feasible to compare the two extension variants due to lower steady-state levels. Evaluating these PD-linked variants at endogenous levels and in other neuronal populations in knockin mouse models would allow their direct comparison, and the cell-based translocation assay that identified wild-type TMEM230 as a flippase inhibitor could be applied to cells or tissues derived from each variant, establishing whether R78L, Wext or PGext has weaker inhibitory effects as our model predicts.

## Conclusions

Model systems effectively demonstrate that TMEM230 is capable of damaging the nigrostriatal dopaminergic pathway *in vivo*, but confirming its status as a PD-linked gene will require further human genetic evidence. Defining the molecular function of TMEM230 at the Golgi could provide insight into how trafficking proteins contribute to dopaminergic neuronal vulnerability, independent of whether *TMEM230* mutations prove causal for PD. Our data do lend support to a role for TMEM230 in regulating dopaminergic neuronal maintenance and viability *in vivo*, and suggest that putative PD-linked variants most likely act via a partial loss-of-function mechanism rather than via a gain-of-function.

## Acknowledgements

The authors thank Ibukunoluwa Sodiya and Molly Soper-Hopper for sample preparation, data acquisition, and analysis of proteomics data. Proteomics experiments were conducted by the VAI Mass Spectrometry Core (RRID:SCR_024903). We thank the VAI Bioinformatics and Biostatistics Core, especially Emily Wolfrum, for their assistance with LIMPA (RRID: SCR_024762). The authors also thank the VAI MiND Program, especially Olivia Licari, for assistance with high-content confocal imaging.

## Funding

The authors are grateful for financial support for these studies from the Van Andel Institute and a stipend from the Van Andel Graduate School (to V.H.).

## Materials and Methods

### Plasmids and antibodies

Human TMEM230 cDNA in pCMV-SPORT6 was obtained from Horizon Discovery (clone ID MHS6278-202756239). TMEM230 cDNA, corresponding to the shorter canonical isoform 2, was cloned into pENTR/D-TOPO (Invitrogen). PD-linked variants were introduced into pENTR-TMEM230 using the QuickChange II Site-Directed Mutagenesis kit (Agilent) and confirmed by Sanger sequencing. Wild-type and variant pENTR clones underwent Gateway recombination into pcDNA3.1/nV5-DEST (Invitrogen) using LR Clonase to generate N-terminal V5-tagged TMEM230 constructs. For proximity labeling, APEX2 cDNA was subcloned into the XbaI and ClaI sites of the corresponding pENTR constructs to generate V5-tagged TMEM230 containing a C-terminal APEX2 tag, which was then inserted into pcDNA3.1/nV5-DEST as above. Empty pcDNA3.1/nV5-DEST vector was used as a control. Primary and secondary antibodies used in this study are listed below based upon application:

| **Immunohistochemistry:** |  |  |  |  |
| **Antibody** | **Host** | **Manufacturer** | **Cat #** | **Dilution** |
|---|---|---|---|---|
| Anti-V5 | Mouse | Thermo Fisher | R96025 | 1:1,000 |
| Anti-TH | Rabbit | Novus Biologicals | NB300-109 | 1:2,000 |
| Anti-IBA1 | Rabbit | FUJIFILM Wako | 019-19741 | 1:1000 |
| Anti-GFAP | Mouse | Atlas Antibodies | AMAb91033 | 1:5,000 |
| Anti-α-Synuclein (clone 42) | Mouse | BD Transduction Laboratories | 610787 | 1:1,000 |
| Anti-α-Synuclein (phospho-Ser129) | Rabbit | Abcam | ab51253 | 1:5,000 |
| Anti-phospho-Tau (Ser202, Thr205) (AT8) | Mouse | Thermo Fisher | MN1020 | 1:500 |
| Biotinylated Goat Anti-Rabbit IgG Antibody | Goat | Vector labs | BA-1000 | 1:500 |
| Biotinylated Goat Anti-Mouse IgG Antibody | Goat | Vector labs | BA-9200 | 1:500 |
| **Immunocytochemistry/Immunofluorescence:** |  |  |  |  |
| **Antibody** | **Host** | **Manufacturer** | **Cat #** | **Dilution** |
| Anti-TMEM230 (C20orf30) | Mouse | Origene | TA504888 | 1:100 |
| Anti-TMEM230 | Rabbit | Thermo Fisher | PA5-66391 | 1:100 |
| Anti-TGN46 | Sheep | Bio-Rad | AHP500GT | 1:200 |
| Anti-GM130 | Mouse | BD Transduction Laboratories | 610822 | 1:200 |
| Anti-LAMP1 | Mouse | Abcam | ab25630 | 1:100 |
| Anti-CI-M6PR | Mouse | Abcam | ab2733 | 1:100 |
| Anti-V5 | Rabbit | Cell Signaling Technologies | 13202S | 1:200 |
| Anti-V5 | Chicken | Thermo Fisher | A190-118A | 1:200 |
| Anti-TH | Chicken | Abcam | ab76442 | 1:500 |
| AlexaFluor-488, -546 or -647, Goat anti-Mouse | Goat | Thermo Fisher | A-11001, A-21133, A-21236 | 1:500 |
| AlexaFluor-488, -546 or -647, Goat anti-Rabbit | Goat | Thermo Fisher | A-11008, A-11010, A-21245 | 1:500 |
| AlexaFluor-488 or -647, Donkey Anti-Sheep | Donkey | Thermo Fisher | A-11015, A-21448 | 1:500 |
| AlexaFluor-488 or -647, Goat anti-Chicken | Goat | Thermo Fisher | A-11039, A-21449 | 1:500 |
| **Western Blotting:** |  |  |  |  |
| **Antibody** | **Host** | **Manufacturer** | **Cat #** | **Dilution** |
| Anti-TMEM230 | Rabbit | Thermo Fisher | 702792 | 1:500 |
| Anti-V5-HRP | Mouse | Thermo Fisher | R961-25 | 1:1,000 |
| Anti-GAPDH | Mouse | Proteintech | 60004-1-Ig | 1:10,000 |
| Goat Anti-Mouse IgG, light chain-specific | Goat | Jackson ImmunoResearch | 115-035-174 | 1:5,000 |
| Mouse Anti-Rabbit IgG, light chain-specific | Mouse | Jackson ImmunoResearch | 211-032-171 | 1:5,000 |

### Cell culture and transient transfection

Human SH-SY5Y neural cells were maintained at 37 °C with 5% CO_2_ in Dulbecco’s-modified Eagle’s medium (DMEM; Thermo Fisher Scientific) supplemented with 10% fetal bovine serum and penicillin/streptomycin. Transient transfection was achieved by transfecting cells with plasmid DNAs using X-tremeGENE HP DNA Transfection reagent (Roche) according to the manufacturer’s instructions. Cells were routinely harvested 48-72 h post-transfection.

### APEX2-based proximity labeling

SH-SY5Y cells were seeded at 3 x 10^6^ per 10-cm dish 24 h prior to transfection. Constructs encoding empty vector (EV) or V5-TMEM230-WT-APEX2 were transfected using X-tremeGENE HP transfection reagent (Roche) at a 1:1 DNA:reagent ratio (6 µg DNA, 6 µl reagent). Cells were maintained for 48 h prior to labeling. For proximity biotinylation, cells were incubated with 500 µM biotin-phenol in serum-free DMEM for 30 min at 37°C. H_2_O_2_ was added directly to the media to a final concentration of 1 mM for exactly 60 secs at RT. The reaction was quenched by three sequential washes with ice-cold Dulbecco’s PBS containing 5 mM Trolox and 10 mM ascorbic acid. Cells were lysed on ice in RIPA buffer (50 mM Tris-HCl pH 7.5, 150 mM NaCl, 0.1% SDS, 0.5% sodium deoxycholate, 1% Triton X-100) supplemented with 1x Complete mini protease inhibitor cocktail (Roche) and rotated for 1 h at 4°C. Lysates were clarified by centrifugation at 15,000 rpm for 15 min at 4°C. A 10 µl input aliquot was reserved, and the remaining lysate was diluted in 500 µl RIPA buffer and incubated overnight at 4°C with Pierce Streptavidin-conjugated beads (Thermo Fisher) pre-washed twice in RIPA buffer. Beads were washed sequentially in 1 ml each of: RIPA buffer (x2), 1 M KCl, 0.1 M Na_2_CO_3_, 2 M urea in 10 mM Tris-HCl (pH 8.0), and RIPA buffer (x2). Biotinylated proteins were eluted from beads in 30 µl of 2x sample buffer supplemented with 2 mM biotin and 20 mM DTT at 95°C for 10 min. Eluates were collected by centrifugation at 1,500 x *g* for 5 min. Three replicates were processed per group. Eluates were resolved a short distance into an SDS-PAGE gel, and the resulting gel bands were excised and processed for LC-MS/MS analysis as described below.

### Mass spectrometry

#### Sample preparation

Gel bands were digested using Tryptic Digestion Kits (Thermo Fisher, PN 89871) with details as follows: destained with 200 µl of de-staining solution, reduced in 30 µl of Reducing Agent Solution containing TCEP at 60 °C for 10 min with shaking at 700 rpm, alkylated with 30 µl of alkylating Agent Solution containing TCEP at RT in the dark for 60 min, shaking at 700 rpm. The proteins were digested by adding 25 µl of digestion solution to each sample and incubated on a Thermomixer at 30°C with shaking at 700 rpm overnight. The supernatants were desalted using PurePep SPE 10 µl Tips (Affinisep, KT-Adapt-TipsPurePep.S.10.96), dried down using a SpeedVac and resuspended with 10 µl of 0.1% TFA in H_2_O

#### Nano Liquid Chromatography-Mass Spectrometry analysis

Each sample was analyzed on an Orbitrap Eclipse (Thermo Scientific) attached to a Vanquish Neo nano UPLC (Thermo Scientific). A FAIMS Pro source (Thermo Fisher Scientific) was located between the nanoESI source and the mass spectrometer. Peptides were separated with a nano HPLC column (75 μm x 20 cm, 1.7 µm C18, P/N HEB07502001718IWF, CoAnn Technologies) and eluted with a linear gradient from 3% to 25% of buffer B in 50 min. Buffer B was then increased to 80% in 5 min and washing with 95% B in 5 min. The selected FAIMS compensation voltage (CV) was applied (−40V, -55V, and -75V) throughout the LC-MS/MS runs. One full MS scan was collected with scan range of 350 to 1200 m/z, resolution of 120 K, standard maximum injection time and Auto Gain Control (AGC). Then, a series of MS2 scans were acquired for the most abundant ions from the MS1 scan using an ion trap analyzer. Ions were filtered with charge 2-5. An isolation window of 1.6_m_/z was used with quadruple isolation mode. Ions were fragmented using higher-energy collisional dissociation (HCD) with a collision energy of 30%.

#### Database search for protein identification

Proteome Discoverer 3.2 (Thermo Scientific) was used to process the raw spectra using the SEQUEST search engine. Database search criteria were as follows: protein database; human proteome sequences. Carboxyamidomethylated (+57 Da) at cysteine residues for fixed modifications, oxidized at methionine (+16 Da) residues, Methionine-loss (−131.040 Da), Acetylation (+42.011 Da) and Methionine-loss+Acetylation (−89.030 Da) at Protein N-terminus for variable modifications, two maximum allowed missed cleavage, 10 ppm MS tolerance, a 0.6 Da MS/MS tolerance.

### APEX2 proximal proteome analysis

#### Data processing and differential abundance analysis

Data were preprocessed prior to analysis with LIMPA (v1.4.0). A blank filtration step was applied to any peptide present in both an experimental sample and any process blank sample: if a peptide abundance value in an experimental sample did not exceed three times the maximum abundance of that peptide across blank samples, the experimental value was converted to NA. The input file was then stratified by comparison of interest for further processing. Within each subsetted dataset, proteins not detected in at least two samples per group were removed, as were proteins with zero or missing variance. For the WT TMEM230 vs empty vector (EV) comparison, only proteins with higher mean values in the WT group following the dpcQuant step were tested for differential abundance. Filtered datasets were analyzed at the protein level following the LIMPA workflow for mass spectrometry data under default data read-in settings. Models were fitted to test the difference between groups for each protein using dpcDE. Moderated t-statistics were generated using eBayes and used to calculate p-values, which were adjusted by the Benjamini-Hochberg method within each contrast.

#### Downstream filtering and protein group resolution

All subsequent analysis was performed in R (v4.6.1). Endogenously biotinylated carboxylases (PC, PCCA, PCCB, MCCC1, MCCC2, ACACA, ACACB, HLCS), keratins and other common sample-handling contaminants (KRTAP, LCE, SPRR, FLG, LOR, IVL family members, albumin and trypsin), and proteins without an assigned gene symbol were excluded. The differential abundance output reports multiple quantification units per gene, comprising a singleton accession and one or more shared-peptide groups. These groups are not nested. Each gene was therefore collapsed to the quantification unit containing the fewest accessions; where several units tied at that minimum, the median log2 fold change and the least favorable adjusted p-value were retained. Proteins for which no unit resolved to a single accession were flagged as ambiguous. Because p-value adjustment was performed prior to this collapse, across a set that included approximately 12% redundant quantification units, adjusted p-values are used as a ranking rather than as calibrated error rates. Proteins were defined as enriched at adjusted *P* < 0.01 and log2 fold change >3 (*n* = 447 of 4,410 quantified proteins). The fold-change threshold was selected by repeating the compartment over-representation analysis across thresholds of 1, 2, 3, and 4 and identifying the point at which endomembrane enrichment was maximized while cytosolic enrichment fell to background.

#### Subcellular compartment annotation and over-representation

Subcellular compartments were assigned using the COMPARTMENTS database (integrated channel, downloaded 09/28/26), retaining assignments with confidence score ≥3. Twelve parent Gene Ontology cellular component terms were mapped to ten compartments.Gene Ontology annotations propagate to parent terms, so a protein annotated only to a subcompartment counted toward its parent compartment. The vesicle category was defined as cytoplasmic vesicle membrane (GO:0030659) rather than the broader vesicle term (GO:0031982), which includes extracellular exosome and is populated largely from proteomic surveys of exosome preparations. Compartment membership is non-exclusive. Over-representation of each compartment among enriched proteins was tested against the proteome detected in the same contrast, rather than against the genome, by two-sided Fisher’s exact test on binary compartment membership, with Benjamini-Hochberg correction across compartments. For display purposes only, each protein was assigned a single compartment corresponding to its highest-confidence call, with ties resolved by a fixed compartment priority.

#### Gene Ontology enrichment

Gene Ontology enrichment was performed in STRING v12.5 using the 447 enriched proteins as the query set and the 4,410 proteins detected in the same contrast as a custom statistical background.

#### Protein interaction network

Physical interactions among enriched proteins were retrieved from STRING v12.5, restricted to the physical subnetwork at high confidence (combined score ≥0.7). Networks were visualized in Cytoscape (v3.10.5) and clustered by Markov clustering using clusterMaker2 (inflation 1.8), with combined score as the edge weight attribute.

### Immunocytochemistry

SH-SY5Y cells were fixed with prewarmed 4% paraformaldehyde/4% sucrose in 0.1 M phosphate buffer (PB) for 15 min at RT, followed by 3 washes with PBS. Cells were permeabilized with 0.3% Triton X-100 in 3% BSA/PBS for 15 min, followed by 3 washes with PBS. Cells were blocked with 3% BSA in PBS for 50 min before incubation with primary antibodies diluted in 3% BSA/PBS overnight at 4°C. Cells were washed 3-5x with PBS and incubated with AlexaFluor-conjugated secondary antibodies (1:500 in 3% BSA/PBS) for 1 h at RT, protected from light. Cells were washed 5x with PBS and incubated with DAPI (1:10,000 in PBS) for 1 h at RT. Plates were sealed and stored at 4°C until imaging.

### Animals

All animal experiments were approved by the Van Andel Institute Institutional Animal Care and Use Committee (IACUC) and conducted in strict accordance with the NIH Guide for the Care and Use of Laboratory Animals. Adult female Sprague-Dawley rats (weighing 180-200 g) were obtained from Charles River Laboratories and used for the stereotaxic delivery of AAV vectors. Rats were provided with food and water *ad libitum*, exposed to a 12 h light/dark cycle, and maintained in a pathogen-free barrier facility.

### Recombinant AAV2/6 virus production

V5-tagged human TMEM230 (WT, R78L, Wext, PGext) cDNAs or an MCS stuffer sequence (empty vector control) were inserted into a pAAV2-mPGK-MCS-WPRE vector. Recombinant AAV2/6 viral vectors were produced and titered by the University of North Carolina Vector Core. Stock titers were 4.3 x 10^12^ viral genomes (vg)/ml (WT), 5.4 x 10^12^ vg/ml (R78L), 4.3 x 10^12^ vg/ml (Wext) and 5.7 x 10^12^ vg/ml (PGext). All constructs were delivered at equivalent titers within each cohort. Viruses were diluted to a final concentration of ∼1.25 x 10^9^ or 5 × 10^9^ vg/µl.

### Stereotaxic surgery

Rats (*n* = 8-12 per vector) underwent unilateral stereotaxic surgery on a Stoelting Motorized Stereotaxic Instrument under isoflurane anesthesia. Animals received a 2 µl injection of one of five AAV2/6 vectors: (1) AAV-MCS (empty), (2) AAV-TMEM230-WT, (3) AAV-TMEM230-R78L, (4) AAV-TMEM230-Wext, or (5) AAV-TMEM230-PGext, targeting the right substantia nigra at coordinates relative to bregma: A-P −5.2 mm; M-L −2.0 mm; D-V −7.8 mm from the brain surface (Paxinos & Watson). Transgene expression was driven by a ubiquitous PGK1 promoter. Vectors were infused at 0.2 µl/min through a 34-gauge steel blunt-tipped needle, which was held in place for 3 min post-injection to prevent reflux. In the low-titer cohort, all five vectors were delivered at 2.5 x 10^9^ vg. In the high-titer cohort, MCS, TMEM230-WT and TMEM230-R78L vectors were administered at 1 x 10^10^ vg. Animals were sacrificed by transcardial perfusion at 12 weeks post-surgery. Subsets of animals from each group were allocated to the different histological, biochemical and imaging analyses described below; the number of animals contributing to each analysis is given in the corresponding figure legend.

### Perfusion-fixation and tissue sectioning

Rats were transcardially perfused with 0.9% saline followed by 4% paraformaldehyde (PFA) in 0.1 M phosphate buffer (pH 7.4). Brains were removed and post-fixed in 4% PFA for 24 h, then cryoprotected in 30% sucrose in PBS until equilibrated. Serial 40 µm-thick coronal sections were cut from fixed-frozen brains on a sliding microtome and stored in cryoprotectant solution at -20°C.

### Biochemical analysis of tissues

Fresh rat brain tissues were rapidly microdissected and homogenized in 6x volumes of Triton lysis buffer (50 mM Tris-HCl, pH 7.5, 150 mM NaCl, 5% glycerol, 1% Triton X-100, 1 mM EDTA, 1X Complete Mini protease inhibitor cocktail [Roche]). Tissues were disrupted using a mechanical homogenizer (IKA T10 basic, Ultra Turrax), and the Triton-soluble fraction was obtained after ultracentrifugation at 100,000 x *g* for 30 min at 4 °C. Pellets were further extracted by sonication in 3x volumes of SDS lysis buffer (50 mM Tris-HCl, pH 7.4, 2% SDS, 1X Complete Mini protease inhibitor cocktail [Roche]) with centrifugation at 21,000 x *g* for 30 min at 25 °C to obtain the SDS-soluble fraction (Triton-insoluble). Protein concentration was determined using the BCA assay (Pierce Biotech).

### Western Blotting

Protein samples (40–80 µg per lane) were resolved by SDS-PAGE on 4-20% gradient gels and transferred to nitrocellulose membranes (0.2 µm, Cytiva) by wet tank transfer. Membranes were blocked in 5% non-fat dry milk in TBS-T for 1 h at RT, then incubated with primary antibodies diluted in 5% milk/TBS-T overnight at 4°C. Membranes were washed in TBS-T and incubated with light chain-specific anti-mouse or anti-rabbit IgG-HRP conjugate secondary antibodies for 1 h at RT. Proteins were visualized by enhanced chemiluminescence (Amersham ECL Prime, Cytiva) and imaged using a FujiFilm LAS-4000 imaging system. Densitometric quantification was performed using Fiji/ImageJ.

### Immunohistochemistry on brain tissue

For Immunohistochemistry (IHC), sections were washed (3 x 10 min in PBS) then quenched for endogenous peroxidase activity by incubation in 0.3% H_2_O_2_ (Sigma) diluted in PBS for 20 min with shaking at RT. Sections were blocked in 10% normal goat serum (NGS; Thermo Fisher Scientific), 0.3% Triton-X100, and 0.4% BSA in PBS for 1 h at RT. Sections were incubated with primary antibody diluted in 2% NGS, 0.3% Triton-X100 in PBS for 48 h at 4°C, followed by biotinylated secondary antibodies (Vector Labs; 1:500) diluted in 2% NGS in PBS for 2 h at RT. After incubation with ABC reagent (Vector Labs) for 1 h at RT, sections were visualized with 3,3’-diaminobenzidine tetrahydrochloride (DAB; Vector Labs). Sections were mounted on Superfrost Plus slides (Thermo Fisher Scientific), counterstained with cresyl violet for TH-stained sections, dehydrated through a graded ethanol series (70%, 95%, 100%; 2 min each) followed by xylene (2 x 2 min), and coverslipped with Entellan (Merck). Images were captured using a using a ScanScope XT slide scanner (Aperio) at 20x magnification.

### Immunofluorescence on brain tissue

For fluorescence immunostaining, brain sections were washed (3 x 10 min in PBST) then blocked with 10% normal goat serum (Thermo Fisher Scientific), 0.4% BSA, and 0.2% Triton-X100 in PBS for 1 h at RT. Sections were incubated with primary antibodies diluted in PBST containing 0.4% BSA for 48-72 h at 4°C, followed by AlexaFluor-488, AlexaFluor-594, or AlexaFluor-647-conjugated secondary antibodies (Thermo Fisher Scientific; 1:500) diluted in PBST containing 0.4% BSA overnight at 4°C, protected from light. Sections were then incubated in DAPI (1:2,000 in PBST) for 1 h at RT. Sections were mounted on Superfrost Plus slides (Thermo Fisher Scientific) and coverslipped using Prolong Diamond mounting medium (Thermo Fisher Scientific).

### Confocal imaging of fluorescence immunostaining

Confocal images were acquired in x, y and z planes using an ImageXpress Confocal HT.ai High-Content microscope (Molecular Devices) equipped with a 60x water-immersion objective and a 60 µm pinhole spinning disc. Tissue immunofluorescence was imaged across 6-9 fields of view per nigral section for 3-4 tissue sections per animal. Cell culture wells were imaged across 6-9 fields of view per well in 24- or 96-well plates. Maximum intensity projections were used for image analysis, and all representative immunofluorescence images shown are maximum-intensity projections of confocal z-stacks.

### Colocalization analysis

Colocalization between endogenous TMEM230 and each subcellular marker was quantified in Fiji/ImageJ. Pearson’s correlation coefficients were calculated from maximum-intensity projections of *n* = 3 images per stain, each containing 15 to 30 cells. CI-M6PR was imaged rather than CD-M6PR because its trafficking is reported to depend on TMEM230.

### CellProfiler analysis pipeline

#### Image analysis

Images were analyzed using custom CellProfiler (v4.2.8) pipelines, one for tissue and one for cultured cells. All images were maximum-intensity projections of confocal z-stacks acquired at 60x (0.1083 µm/pixel); reported areas and perimeters are therefore two-dimensional projected measurements.

#### Tissue

TH-immunoreactive cell bodies were isolated by suppressing neurite-scale features and enhancing cell-body-scale features in the TH channel, then segmented by adaptive thresholding. Nuclei were segmented from DAPI. GM130 and V5 objects were segmented independently by adaptive thresholding and assigned to their parent cell body.

#### Cultured cells

Nuclei were segmented from DAPI and perinuclear regions were defined by expanding each nucleus by up to 3.25 µm. Since these regions capture perinuclear Golgi rather than the full cell, region area is not a measure of cell size; Golgi content is expressed relative to region area. GM130 and TGN46 objects were segmented independently and assigned to their parent region.

#### Classification of transgene-expressing cells

Cells were classified as V5-positive if they contained at least one segmented V5-TMEM230 object. V5 objects in cultured cells were identified using a global threshold. Classifier specificity was verified against the negative control in every experiment. Golgi objects were not size-filtered; the smallest detected object had an equivalent diameter of 0.35 µm, above the lateral resolution limit of ∼0.23 µm.

### CellProfiler data analysis

Analyses were performed in R (v4.6.1). Cell-level measurements were averaged within animal (tissue) or well (culture) within each V5 class, and the animal or well was used as the unit of replication throughout. Three measures were quantified per cell in both systems: number of Golgi objects; total Golgi area divided by cell or perinuclear region area; and total Golgi perimeter divided by total Golgi area, in which lower values indicate larger or smoother Golgi elements. In tissue, soma area was quantified as a fourth measure. All measures were analyzed on a log scale and effects are reported as percent differences. Golgi object counts were averaged within unit before log transformation, as 16 to 18% of cells contained no Golgi objects. V5+ and V5- cells from the same animal or well were compared by paired *t*-test on the unit-level differences, separately for each construct. Comparing within-unit differences rather than V5-positive cells directly preserves the internal control and removes any factor that shifts a whole unit, including perfusion, section thickness and staining in tissue and seeding density, transfection efficiency and plate position in culture. A unit contributed only if it yielded at least 5 cells (tissue) or 20 cells (culture) in both V5 classes, and a construct was analyzed only if at least three units met this criterion; constructs below this threshold are shown in figures without statistical comparison. No between-condition comparison of raw values was performed. Effects are reported as the estimate with the 95% confidence interval, together with the minimum detectable effect at 80% power. *P*-values were adjusted by the Benjamini-Hochberg procedure within each experiment and, in cultures, separately within the cis and trans Golgi compartments; unadjusted and adjusted values are both reported. Differences between constructs were assessed by comparing the unit-level differences across constructs using Welch’s one-way ANOVA with pairwise Welch *t*-tests.

### Stereological quantification of neurons

Unbiased stereological estimation of TH-positive dopaminergic neurons and total Nissl-positive neurons in the substantia nigra pars compacta (SNpc) was performed using the optical fractionator probe in StereoInvestigator software (MicroBrightField Biosciences). Every fourth serial coronal section (40 µm thickness) spanning the entire rostrocaudal extent of the SNpc was immunostained for TH and counterstained with cresyl violet. Systematic random sampling was performed using a grid of 150 x150 µm with a counting frame of 65 x 65 µm, a dissector height of 20 µm, and a top guard zone of 5 µm. Sections were viewed under a 100x oil immersion objective on a ZEISS Axio Imager 2. All counts were performed by investigators blinded to the experimental group. Neuronal loss was calculated as ([contralateral count − ipsilateral count] / contralateral count) x 100, such that higher values indicate greater neuronal loss.

### Quantitative neuropathology analyses

Digital images of 40 µm coronal sections were captured at 20x magnification using a ScanScope XT slide scanner (Aperio) at a resolution of 0.5 µm/pixel. Image quantification was performed using the Area Quantification module in HALO image analysis software (Indica Labs). Analysis thresholds were independently optimized for each immunostain (V5, pSer129-αSyn, total αSyn, pTau, GFAP, Iba1, and striatal TH) to detect positive staining across regions of both high and low pathology density while excluding background. For each section, the ipsilateral and contralateral substantia nigra or striatum were manually outlined, and the percentage area of positive staining was quantified using the positive pixel algorithm. Positive pixels were defined by a minimum intensity threshold, such that pixels at or above that intensity (i.e., darker) were counted as positive. Positive pixel counts were normalized to the total outlined area of each section to account for variability in region size. A randomly selected subset of animals per group was processed for each immunostain and batch analyzed in HALO using identical parameters; the number of animals contributing to each measurement is given in the corresponding figure legend. Analyses were performed by investigators blinded to the experimental group. For striatal TH, transgene expression in the substantia nigra was quantified as the percent V5-positive area of the outlined ipsilateral region. Loss of striatal TH-positive fiber density was calculated as ([net OD non-injected − net OD injected] / net OD non-injected) x 100, such that higher values indicate greater dennervation.

### Catwalk digital gait analysis

Motor performance was assessed using the CatWalk XT (version 10.1; Noldus Information Technology) automated gait analysis system. The system uses a glass-floor walkway with fluorescent light transmitted through the glass to illuminate and track paw contacts. Animals were acclimated to the walkway for two consecutive days (one session per day) prior to testing. On the test day, animals completed runs until a minimum of six compliant runs were recorded. A compliant run was defined as having less than 60% maximum speed variability and a total duration between 0.5 and 30 s. Runs were initiated automatically when an animal entered the camera’s field of view and terminated upon exit. All gait parameters were analyzed using CatWalk XT software default settings. Parkinson’s disease-relevant gait parameters analyzed included print area, mean intensity, swing duration, swing speed, stride length, stance duration, step cycle, and base of support.

### Cylinder test and Swing test

Motor asymmetry was assessed using either the cylinder test or the tail suspension swing test. For the cylinder test, forelimb use was evaluated by placing each rat in a transparent cylinder (26 cm diameter × 39 cm height) and recording behavior over a 10-min period. A camera was positioned above the cylinder to capture forelimb contacts with the cylinder wall. Forelimb contacts were scored by an observer blinded to experimental group. Data are presented as percentage of contralateral (left) forepaw use, calculated as: [(contralateral contacts + 0.5 × both) / (ipsilateral + contralateral + both)] x 100. A score of 50% indicates symmetric forelimb use; scores below 50% indicate ipsilateral preference and scores above 50% indicate contralateral preference.

For the swing test, rats were gently suspended by the tail base for 5 seconds in front of a camera, returned to the home cage for 10 seconds, and repeated for six trials. The direction of each swing made while suspended was recorded by an observer blinded to experimental group. Data are presented as percentage of contralateral swings, calculated as: (number of contralateral swings / total swings) x 100. In rats with a unilateral nigrostriatal lesion, contralateral swing bias is expected, reflected as an increase in percent contralateral swings above 50%.

### Statistical analysis

Statistical analyses were performed in GraphPad Prism 10 or in R (v4.6.1), and graphs were generated in the same software. Data are presented as mean ± SEM throughout, exact *P* values are reported in each figure, and unless a legend states otherwise each plotted point is one animal (tissue) or one well (culture). Stereological neuronal counts and striatal TH-positive fiber density were compared across groups by one-way ANOVA with Tukey’s multiple comparisons test. Neuropathological marker quantification and all behavioral measures were compared against the MCS control group by one-way ANOVA with Dunnett’s post-hoc correction. Percent V5-positive area was compared using WT as the reference group, since MCS animals do not express a V5-tagged construct. In the lower titer cohort, this was done by one-way ANOVA with Dunnett’s post-hoc correction. In the higher-titer cohort, only two groups expressed a V5-tagged construct, so the comparison was made by unpaired two-tailed Student’s *t*-test. Golgi morphology was analyzed as described under CellProfiler data analysis, using paired *t*-tests on unit-level differences between V5+ and V5- cells with Benjamini-Hochberg correction within each experiment, and Welch’s one-way ANOVA with pairwise Welch *t*-tests for comparisons between constructs. Proteomic differential abundance, compartment over-representation, Gene Ontology enrichment and network analyses were performed as described under APEX2 data analysis.

## Notes

### Competing Interest Statement

The authors have declared no competing interest.

