## Supplemental Figures for "*TMEM230*, a putative gene linked to Parkinson’s disease, encodes a Golgi complex-resident protein that regulates Golgi morphology and dopaminergic neurodegeneration"

### Supplementary Data

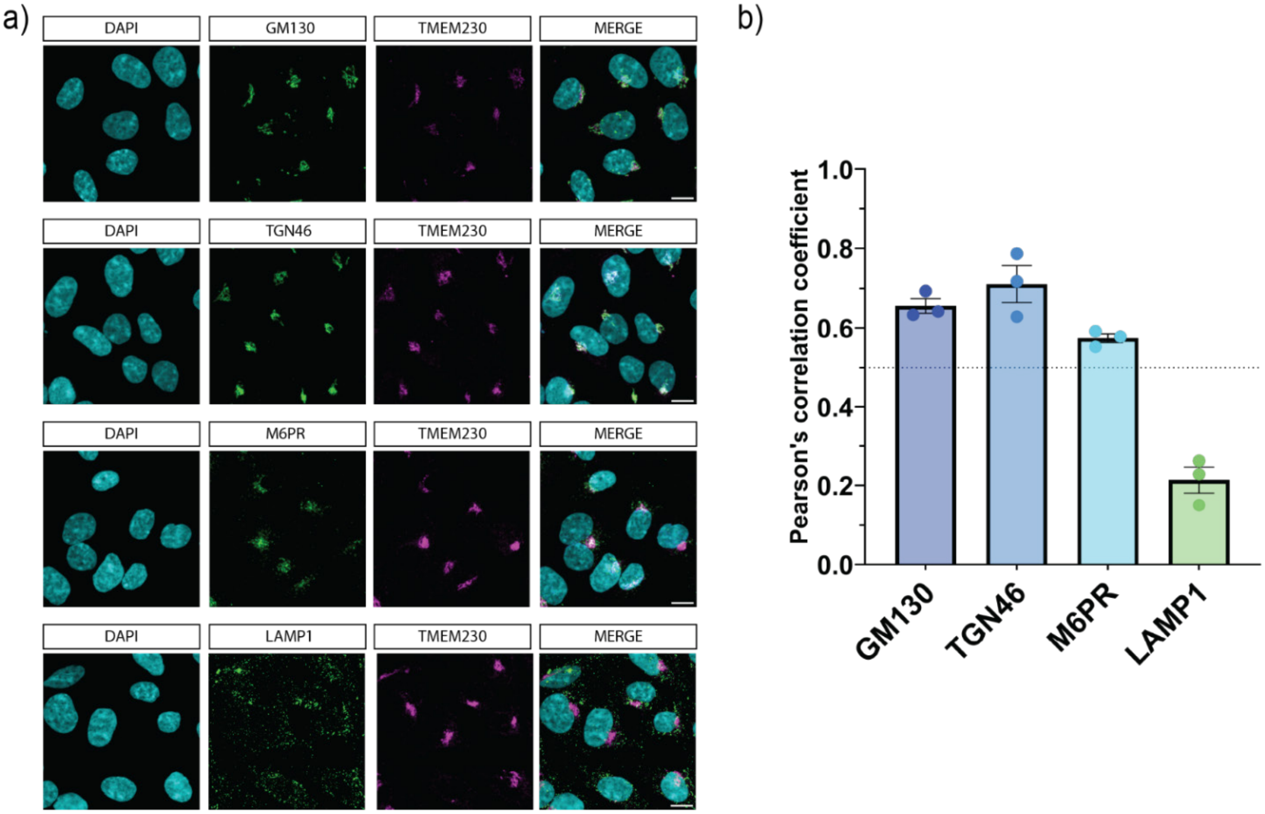



**Supplementary Figure 1. Endogenous TMEM230 co-localizes with Golgi markers in SH-SY5Y cells.** **a**) Representative confocal images of SH-SY5Y cells immunostained for endogenous TMEM230 together with GM130 (*cis*-Golgi), TGN46 (*trans*-Golgi network), CI-M6PR or LAMP1 (lysosomes and late endosomes). Scale bar: 10 µm. **b**) Co-localization of endogenous TMEM230 with each marker by Pearson’s correlation coefficient, from three images per stain with 15 to 30 cells per image (mean ± SEM, $n = 3$ images/marker). The dotted line indicates a coefficient of 0.5.

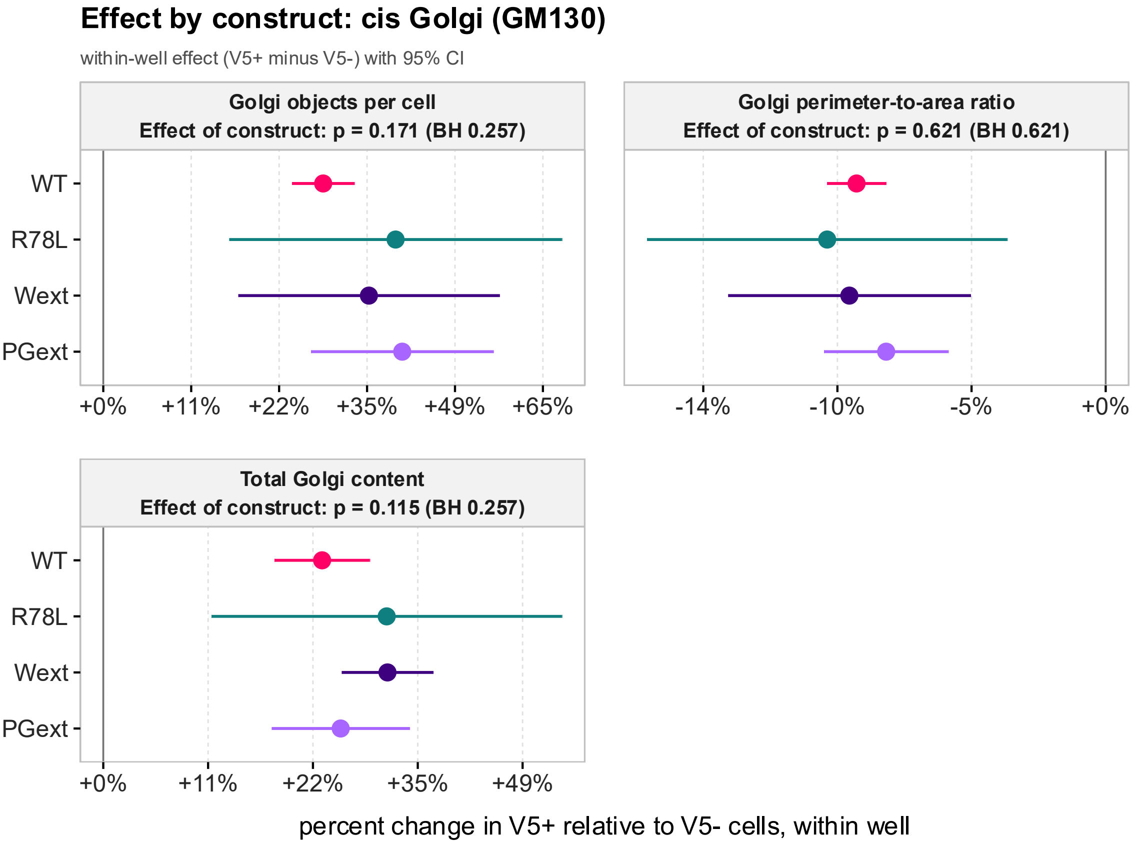


**Supplementary Figure 2. Comparison of TMEM230 variant effects on *cis*-Golgi (GM130) morphology in SH-SY5Y cells.** Each point is the within-well effect for one well, the difference between V5+ and V5- cells from that well, with its 95% confidence interval, expressed as a percent change ($n = 4$ wells/construct). Constructs were compared by Welch’s one-way ANOVA on the well-level differences, with $P$ values indicated and Benjamini-Hochberg adjusted values in parentheses, corrected across the three outcomes within this compartment. No construct differed from any other on any measure (Golgi objects per cell, $P = 0.171$; total Golgi content, $P = 0.115$; Golgi perimeter-to-area ratio, $P = 0.621$).

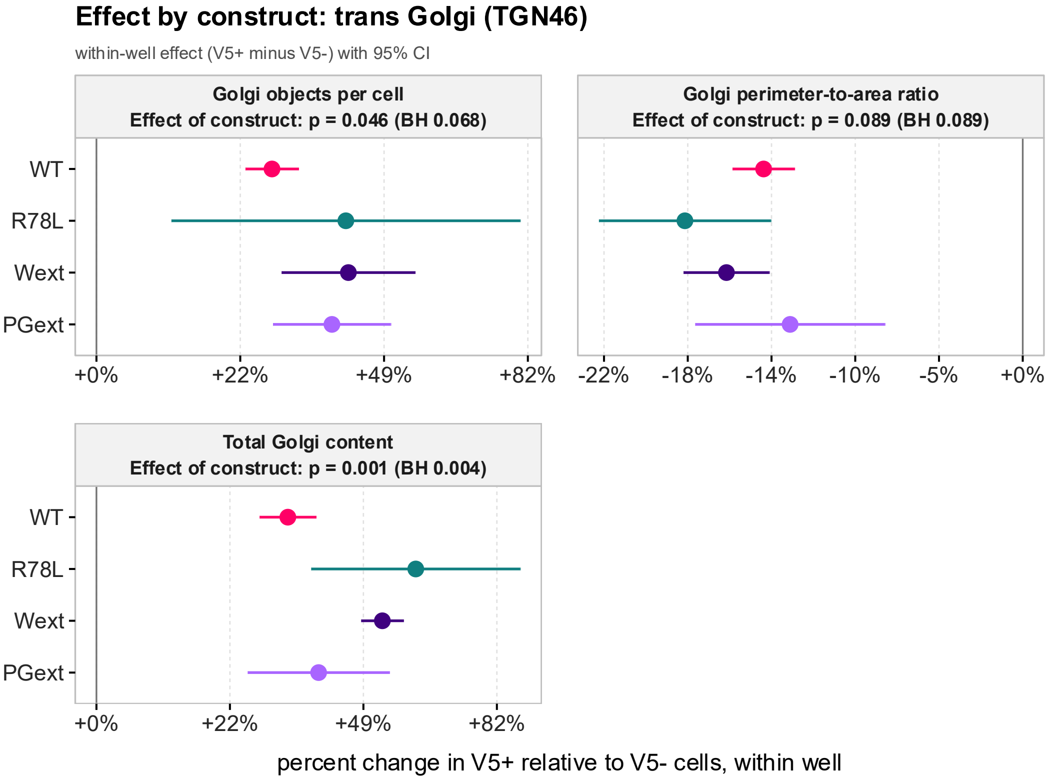


**Supplementary Figure 3. Comparison of TMEM230 variant effects on *trans*-Golgi (TGN46) morphology in SH-SY5Y cells.** Each point is the within-well effect for one well, the difference between V5+ and V5- cells from that well, with its 95% confidence interval, expressed as a percent change ($n = 4$ wells/construct). Constructs were compared by Welch’s one-way ANOVA on the well-level differences, with $P$ values indicated and Benjamini-Hochberg adjusted values in parentheses, corrected across the three outcomes within this compartment. Only total Golgi content differed between constructs ($P = 0.001$, adjusted $P = 0.004$). Golgi objects per cell ($P = 0.046$, adjusted $P = 0.068$) and the Golgi perimeter-to-area ratio ($P = 0.089$, adjusted $P = 0.089$) did not differ after correction.

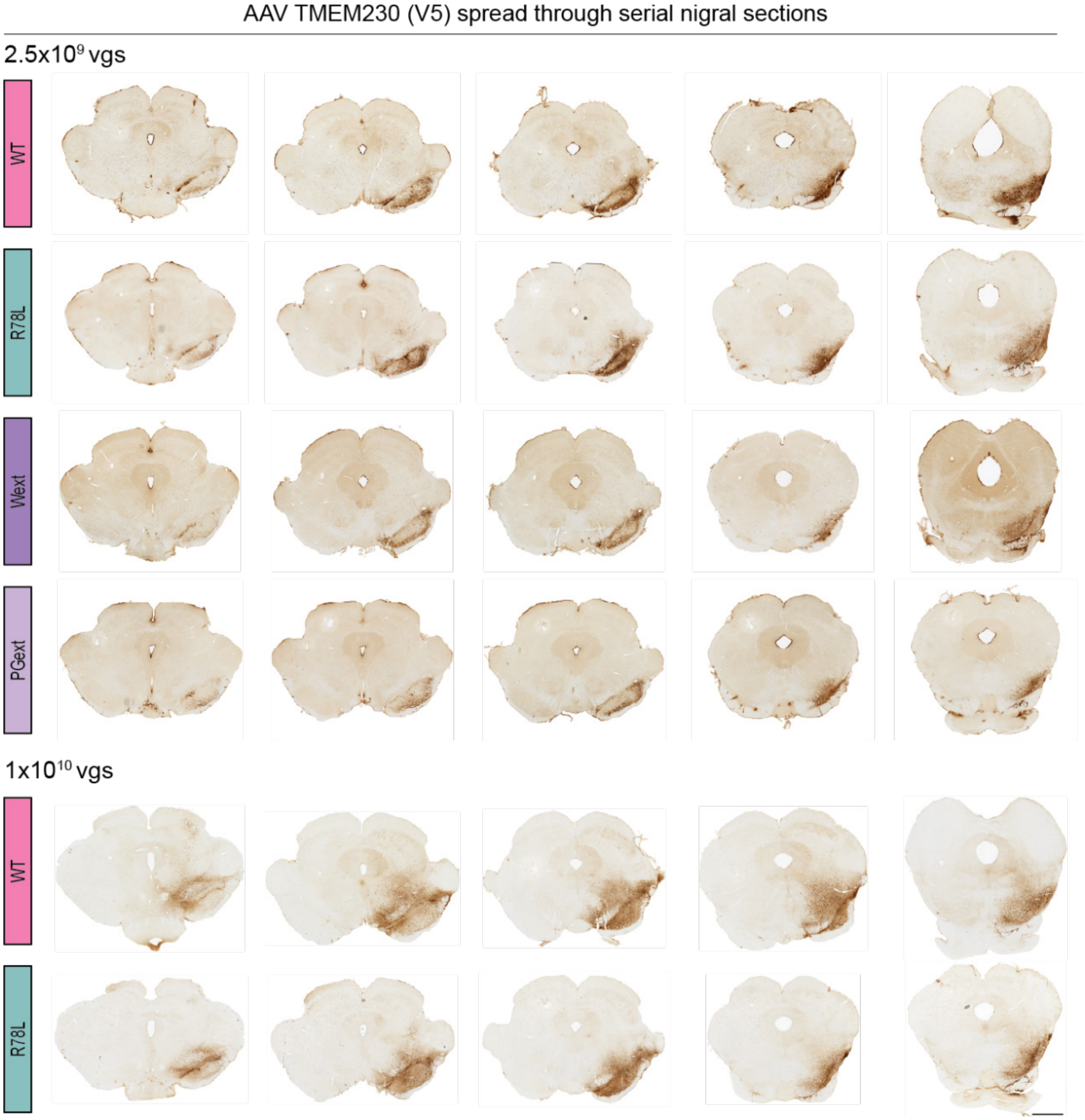



**Supplementary Figure 4. Distribution of V5-TMEM230 variants across sequential substantia nigra sections. a**) Images of representative sequential nigral sections showing the rostrocaudal distribution of anti-V5 (TMEM230) immunoreactivity in the injected substantia nigra of rats at 12 weeks following AAV-TMEM230 (WT or variants) delivery at a titer of $2.5 \times 10^9$ vg or $1 \times 10^{10}$ vg. Scale bar: 1 mm.

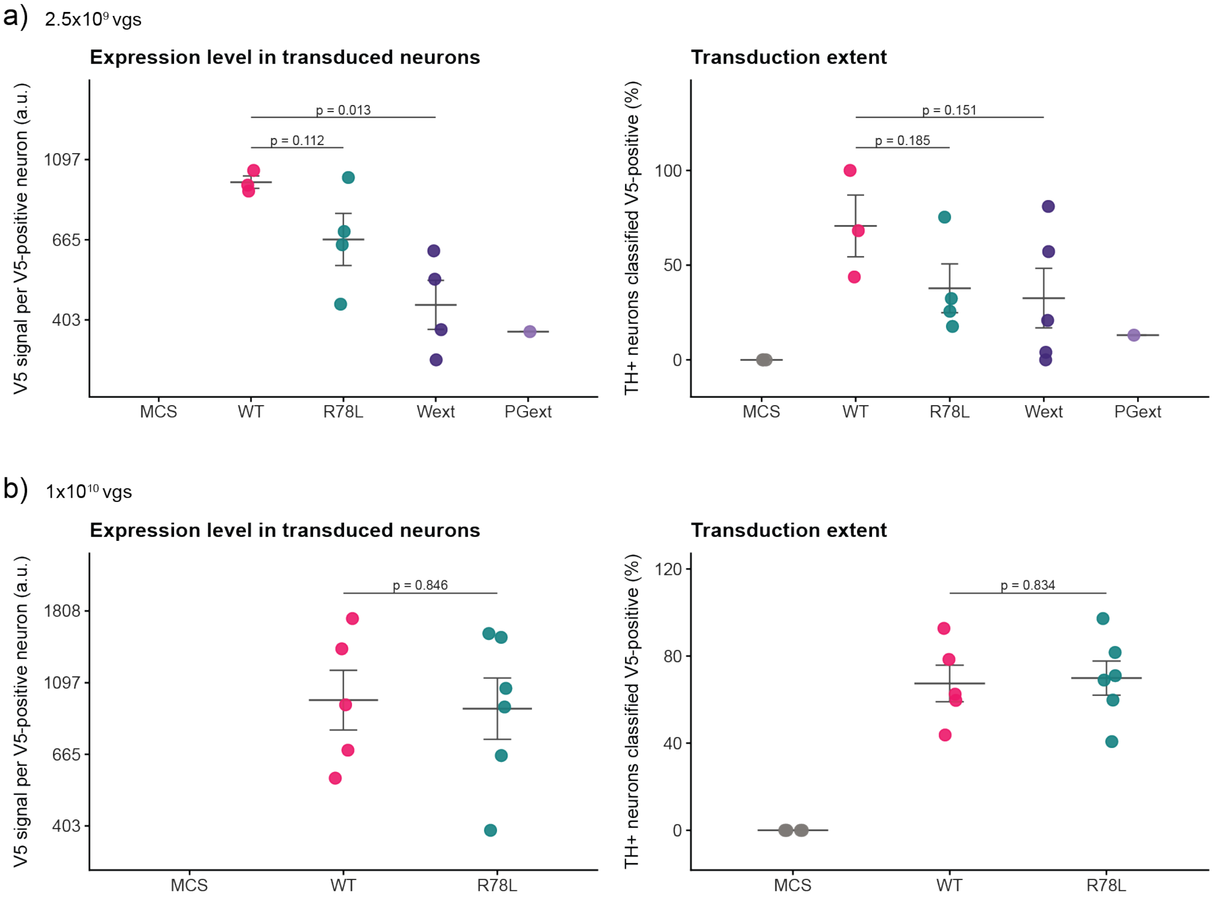


**Supplementary Figure 5. AAV-TMEM230 transgene expression level and transduction in nigral dopaminergic neurons.** Rats were injected with AAV vectors at a titer of **a**) $2.5 \times 10^9$ vg or **b**) at $1 \times 10^{10}$ vg. Left panels show V5-TMEM230 expression levels in the nigra, expressed as the mean integrated V5 signal per V5+ neuron (log scale, arbitrary units). Right panels show AAV-TMEM230 transduction extent in the nigra, expressed as the percentage of TH-positive neurons classified as V5+. AAV-MCS-injected animals do not contain a V5-tagged protein and serve as a negative control. Each construct was compared with WT by Welch’s *t*-test with the animal as the unit of replication, Benjamini-Hochberg adjusted within each measure. Mean ± SEM, with **a**) $n = 3$ (WT), 4 (R78L), 5 (Wext); PGext ($n = 1$) is shown without statistical comparison. **b**) $n = 5$ (WT), 6 (R78L).

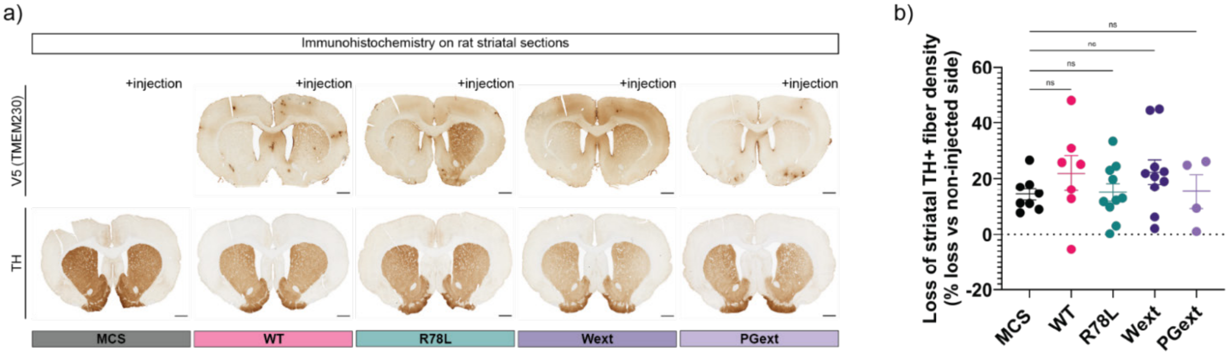


**Supplementary Figure 6. Low titer expression of TMEM230 variants does not induce degeneration of striatal TH-positive nerve terminals. a**) Representative images of striatal sections subjected to DAB immunohistochemistry with anti-V5 (V5-TMEM230) and anti-TH antibodies at 12 weeks after unilateral intranigral injection of AAV vectors (MCS, WT, R78L, Wext or PGext TMEM230; at $2.5 \times 10^9$ vg). Modest V5-TMEM230 immunoreactivity is detectable in the striatum. Scale bar: 1 mm. **b**) Quantitation of striatal TH-positive fibers by optical density, expressed as percent loss in the injected relative to the non-injected hemisphere. Mean ± SEM, $n$ = 4-9 rats/vector. n.s., non-significant by one-way ANOVA with Dunnett’s post-hoc correction, as indicated.

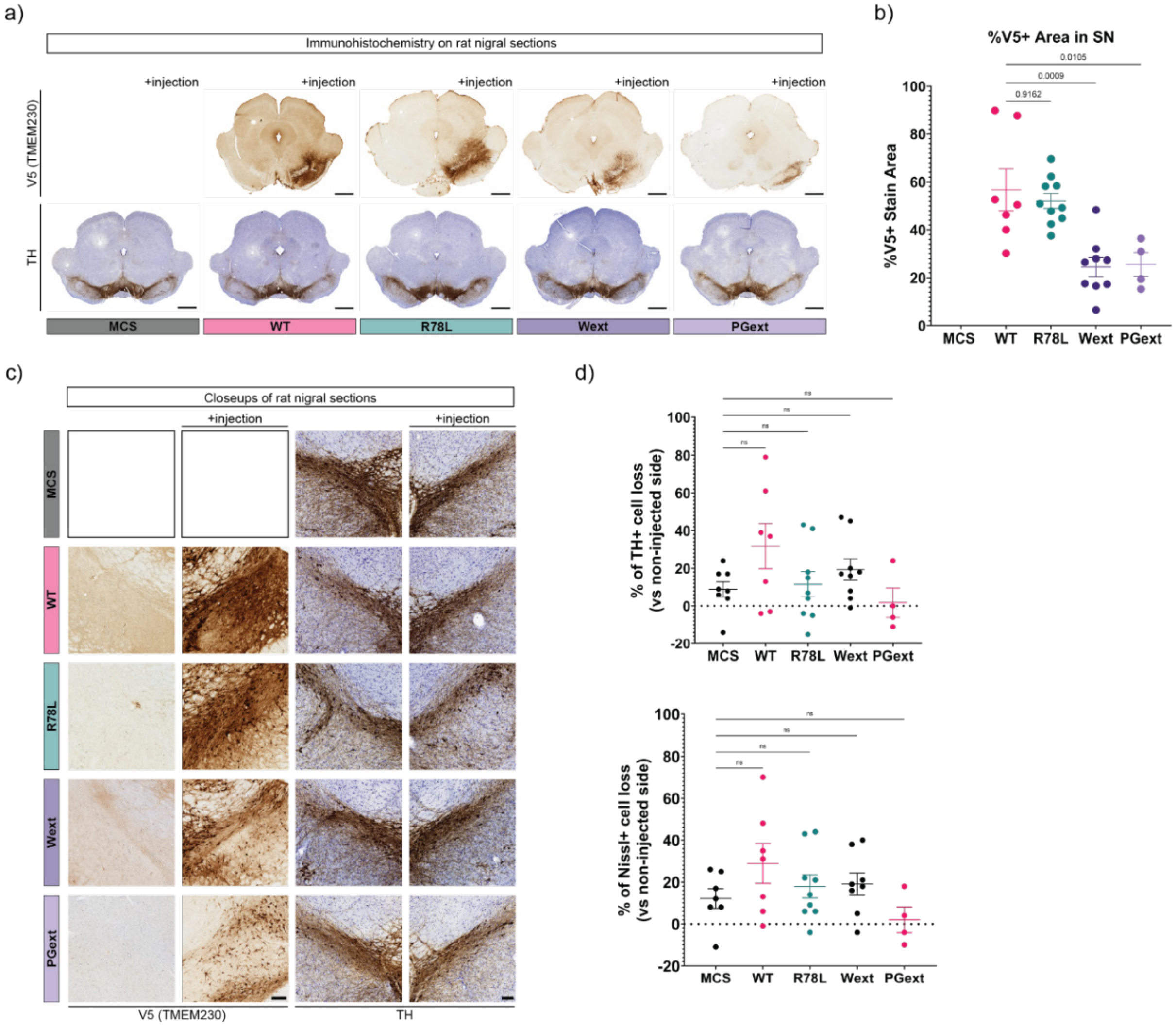


**Supplementary Figure 7. Low titer expression of TMEM230 variants does not induce dopaminergic neurodegeneration.** **a**) Representative images of substantia nigra sections subjected to DAB immunohistochemistry with anti-V5 (V5-TMEM230) and anti-TH antibodies at 12 weeks after unilateral intranigral injection of AAV vectors (MCS, WT, R78L, Wext or PGext TMEM230; at $2.5 \times 10^9$ vg). Scale bar: 1 mm. **b**) Graph indicating percent V5-TMEM230-positive area in the ipsilateral substantia nigra pars compacta. Mean ± SEM, *n* = 4-10 rats/vector. *P* values are indicated compared to WT by one-way ANOVA with Dunnett’s post-hoc correction. Wext and PGext TMEM230 levels are significantly lower than WT. MCS animals do not express a V5-tagged protein and are shown for reference only. **c**) High magnification images of anti-V5 (V5-TMEM230) and anti-TH immunostaining in the rat substantia nigra. Scale bar: 100 µm. **d**) Stereological estimates of nigral TH-positive dopaminergic and total Nissl-positive neuron number, expressed as percent neuronal loss in the injected nigra relative to the non-injected nigra. Mean ± SEM, *n* = 4-10 rats/vector. n.s., non-significant by one-way ANOVA with Dunnett’s post-hoc correction.

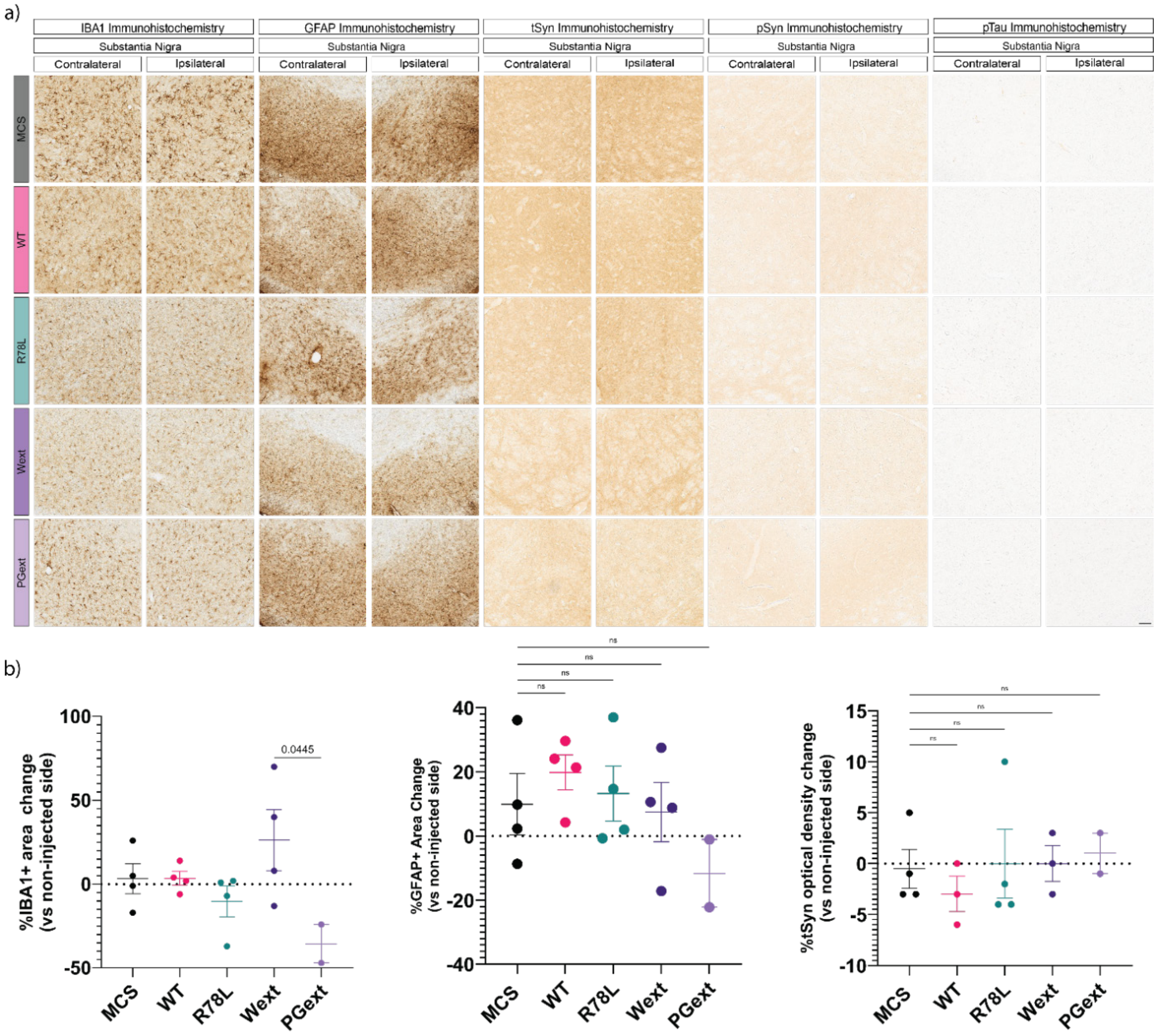


**Supplementary Figure 8. Low titer expression of TMEM230 variants fails to induce neuropathological changes in the rat substantia nigra. a)** Representative images of Iba1 (microglia), GFAP (astrocytes), total α-synuclein (tSyn), phospho-Ser129-α-synuclein (pSyn), and phosphorylated tau (pTau, AT8) immunostaining in the substantia nigra pars compacta at 12 weeks post-injection of AAV vectors (MCS, WT, R78L, Wext or PGext TMEM230; at $2.5 \times 10^9$ vg). Scale bar: 100 µm. **b**) Digital pathology quantification of each marker in the substantia nigra pars compacta, expressed as the percent change in the ipsilateral relative to the contralateral hemisphere. Iba1 and GFAP are reported as percent stain-positive area and total α-synuclein as average optical density. pSyn and pTau were imaged but not quantified, as no positive immunostaining was detected in either hemisphere for any group. Mean ± SEM, *n* = 2-4 rats/vector. *P* values are indicated for pairwise comparisons by one-way ANOVA with Dunnett’s post-hoc correction. n.s., non-significant relative to MCS.

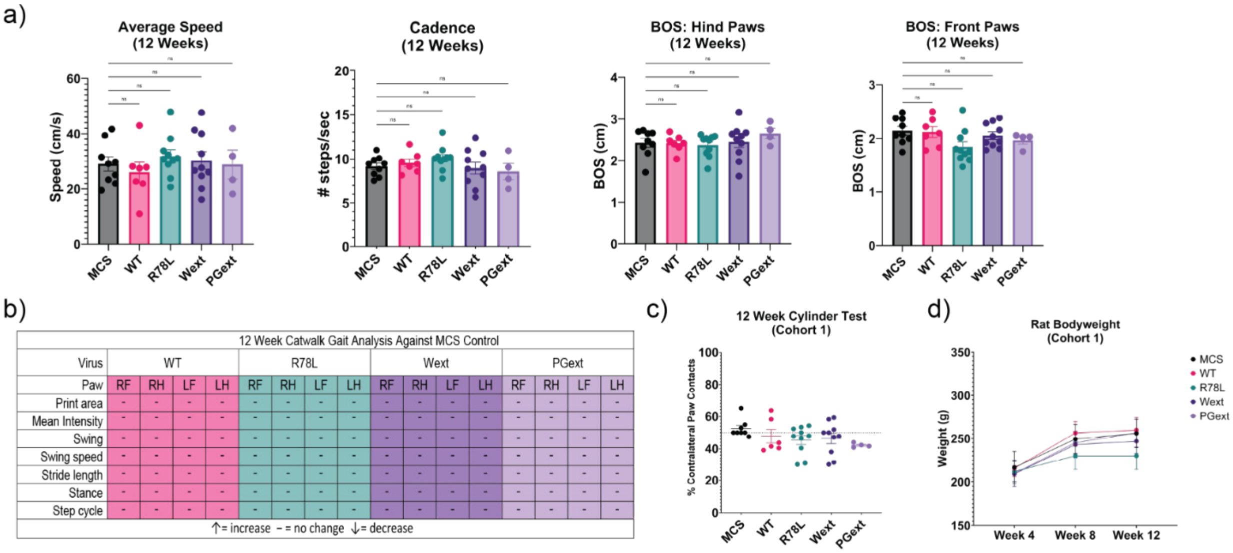



12 Week Catwalk Gait Analysis Against MCS Control

| Virus | WT | | | | R78L | | | | Wext | | | | PGext | | | |
|---|---|---|---|---|---|---|---|---|---|---|---|---|---|---|---|---|
| Paw | RF | RH | LF | LH | RF | RH | LF | LH | RF | RH | LF | LH | RF | RH | LF | LH |
| Print area | - | - | - | - | - | - | - | - | - | - | - | - | - | - | - | - |
| Mean Intensity | - | - | - | - | - | - | - | - | - | - | - | - | - | - | - | - |
| Swing | - | - | - | - | - | - | - | - | - | - | - | - | - | - | - | - |
| Swing speed | - | - | - | - | - | - | - | - | - | - | - | - | - | - | - | - |
| Stride length | - | - | - | - | - | - | - | - | - | - | - | - | - | - | - | - |
| Stance | - | - | - | - | - | - | - | - | - | - | - | - | - | - | - | - |
| Step cycle | - | - | - | - | - | - | - | - | - | - | - | - | - | - | - | - |

↑= increase − = no change ↓= decrease

**Supplementary Figure 9. Low titer expression of TMEM230 variants does not induce motor deficits or gait alterations in rats.** a) CatWalk digital gait analysis of the low-titer cohort at 12 weeks post-injection of AAV (MCS, WT, R78L, Wext or PGext TMEM230; at $2.5 \times 10^9$ vg): average speed, cadence (steps/second) and base of support (BOS, the distance in cm between parallel forelimb and hindlimb paws). Mean ± SEM, *n* = 4-10 rats/vector. n.s., non-significant compared to MCS as indicated, by one-way ANOVA with Dunnett’s post-hoc correction. **b**) Individual paw CatWalk gait parameters at 12 weeks compared to AAV-MCS rats. RF, Right forward; RH, right hind; LF, left forward; LH, left hind. No parameter differed from MCS control. **c**) Cylinder test indicating percent forelimb contacts. Mean ± SEM, *n* = 4-10 rats/vector. n.s., non-significant compared to MCS. **d**) Body weight (grams) monitored monthly over 4-12 weeks. Mean ± SEM, *n* = 4-10 rats/vector. n.s., non-significant compared to MCS.

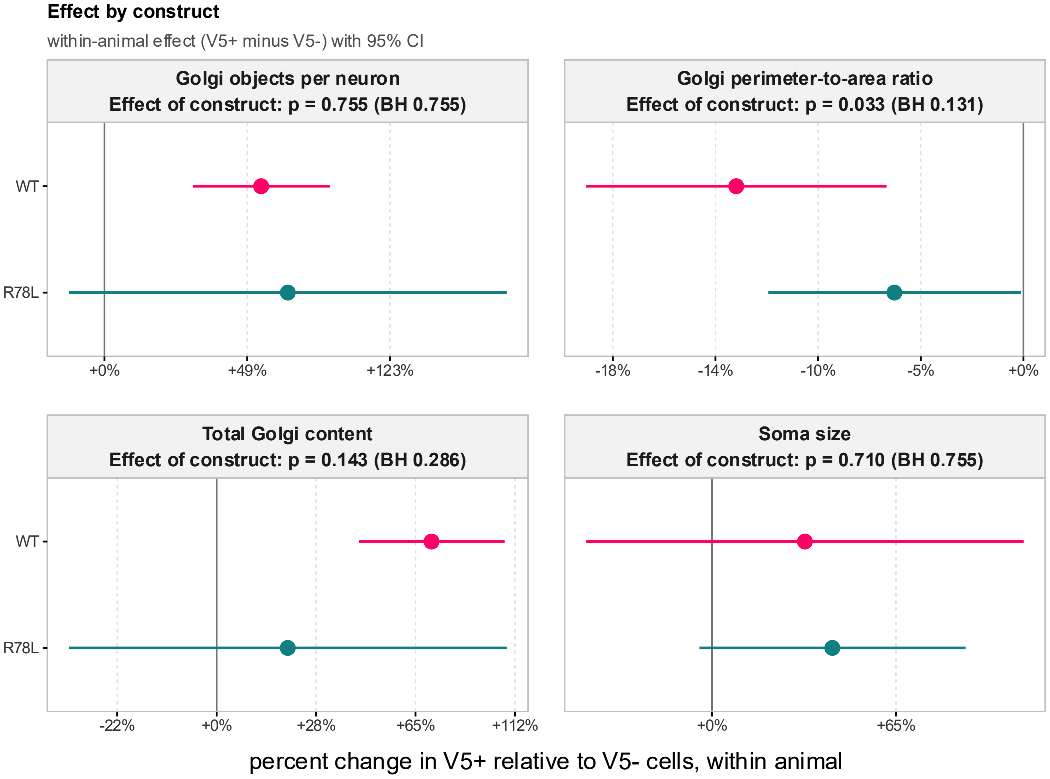



**Supplementary Figure 10. Comparison of TMEM230 variant effects on Golgi morphology in nigral dopaminergic neurons at high AAV titer.** Each point is the animal as the unit of replication and the within-animal difference between V5+ and V5- neurons as the effect. WT $n = 3$ animals, R78L $n = 5$ animals. Constructs were compared by Welch’s one-way ANOVA on the animal level differences, with $P$ values indicated and Benjamini-Hochberg adjusted values in parentheses, corrected across the four outcomes within this compartment. No construct differed from any other on any measure (Golgi objects per neuron, $P = 0.755$; Golgi perimeter-to-area ratio, $P = 0.033$, adjusted $P = 0.131$; total Golgi content, $P = 0.143$; soma size, $P = 0.710$).

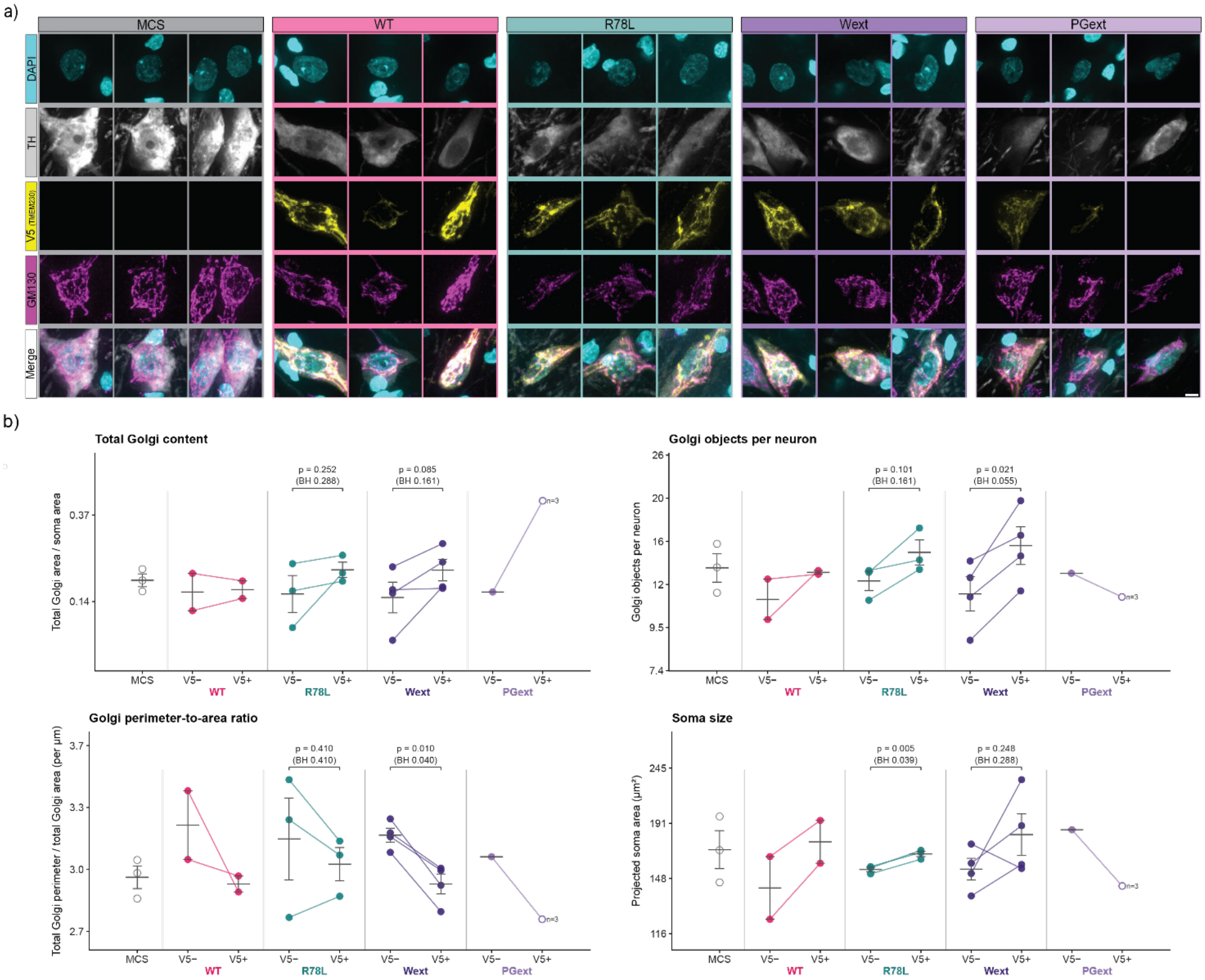



**Supplementary Fig. 11. Low titer TMEM230 variant expression has a limited impact on Golgi morphology in nigral dopaminergic neurons. a**) Representative confocal images of GM130-positive Golgi morphology in TH-positive (and V5-positive) dopaminergic neurons of the rat substantia nigra pars compacta at 12 weeks post-injection of AAV vectors (MCS, WT, R78L, Wext or PGext TMEM230). Scale bar: 5 µm. **b**) GM130-positive Golgi objects were segmented within individually identified TH-positive neuronal cell bodies in CellProfiler, and neurons were classified as V5+ or V5- by the presence of a segmented V5 object. Four measures were quantified per neuron (Golgi content, objects per neuron, perimeter-to-area ratio, and TH+ soma size). Neurons were averaged within animal within V5 class, and V5+ neurons were compared with V5- neurons from the same animal by paired *t*-test. *P* values are indicated between V5+ and V5- neurons for each vector, with Benjamini-Hochberg adjusted values in parentheses. Mean ± SEM, WT $n = 2$ animals, R78L $n = 3$, Wext $n = 4$, PGext $n = 1$. MCS is shown for reference only. Given the limited number of animals, statistical comparisons are only shown for R78L and Wext. For PGext, the single animal contributed three V5+ neurons as annotated on the plot. Each point is one animal mean, with lines joining V5- to V5+ means from the same animal.

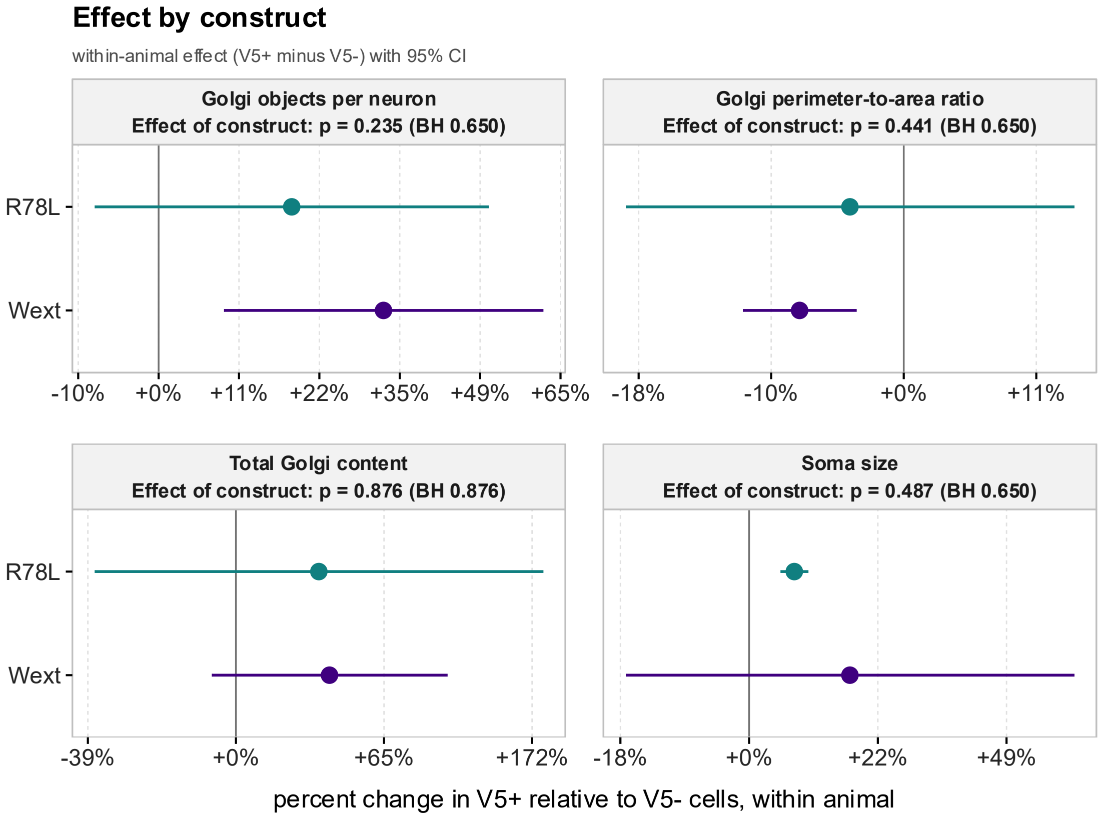



**Supplementary Figure 12. Comparison of TMEM230 variant effects on Golgi morphology in nigral dopaminergic neurons at low AAV titer.** Each point is the animal as the unit of replication and the within-animal difference between V5+ and V5- neurons as the effect. Only R78L ($n = 3$ animals) and Wext ($n = 4$ animals) met the inclusion criterion of at least three animals with sufficient neurons in both V5 classes; WT ($n = 2$) and PGext ($n = 1$) are not shown. Constructs were compared by Welch’s one-way ANOVA on the animal level differences, with $P$ values indicated and Benjamini-Hochberg adjusted values in parentheses, corrected across the four outcomes within this compartment. No construct differed from any other on any measure (Golgi objects per neuron, $P = 0.235$; total Golgi content, $P = 0.876$; Golgi perimeter-to-area ratio, $P = 0.441$; soma size, $P = 0.487$).
